# Cellular ion homeostasis: modeling the autonomous regulation of cell volume and membrane tension

**DOI:** 10.64898/2026.12.16.774561

**Authors:** Catherine E Morris, Ziyi E Liu, Béla Joos

## Abstract

Cellular ion homeostasis is the always-on feedback process by which animal cells maintain and, if transiently perturbed, restore to steady-state (="feedback set-point") their solute concentrations, volume, and membrane potential. Its mechanism: the Pump-Leak/Donnan effector (P-L/D) process. Upon sustained shrink/swell perturbations, cells simply osmo-adjust their P-L/D set-point, unless, critically, shrinking/swelling recruits add-on machinery that allows for autonomous osmo-regulation to a desirable set-point. Charge difference (CD) approach modeling of perturbed cells, used here, simultaneously tracks all P-L/D system elements, plus add-ons. Apart from erythrocytes, whose regulatory processes have been modeled in exquisite detail, CD modeling of most cell-types has lagged. Here, to illustrate how the always-on P-L/D process necessarily underlies mechano-osmotic regulation, we devised a "biophysical toy", IT-CD (Ion&Tension homeostasis CD). Its continually monitored volume serves as proxy for membrane strain (thence tension). Upon sustained swell/shrink perturbations, IT-CD’s tension-sensitive regulatory machinery prevents membrane rupture/floppiness. IT-CD’s osmo-shock range ("safe" versus "rupture-inducing") is identified, then various osmo-recruitable "machinery" is tested. Augmented with rudimentary strain/floppiness redressing machinery, IT-CD variants autonomously and robustly achieve: A) membrane tension homeostasis (or buffering), B) tension-sensitive surface area regulation, and C) two versions of regulatory volume decrease ("RVD"). Simultaneous trajectory sets that reveal cause-and-effect interactions and feedback cross-talk are explained in detail. The code, PLDmechCD, is provided in GitHub in repository https://github.com/BelaJoos/Cellular-ion-homeostasis-PLDmechCD. It covers IT-CD variants plus the neuron and muscle CD models revisited here to explain P-L/D osmo-adjustment. With cell-type appropriate modifications/additions, PLDmechCD could be used to address a plethora of physiological, developmental and pathological cellular ion homeostasis scenarios.

**Summary:** Always-on cellular ion homeostatic feedbacks autonomously maintain/restore a cell’s steady-state and, when appropriate, regulate it. The modeling suite, PLDmechCD, detailed here and offered as a "general physiology" toolkit, generates simultaneous trajectories for every system component, thereby elucidating the dynamics and determinants of autonomous regulation.

## Introduction

In animal cells, cellular ion homeostasis is "always-on". This energy-consuming feedback process arose in early eukaryotes without cell walls, letting them safely sequester nucleic acids, amino acids, sugars, peptides, proteins. Many of these signature molecules of cellular life are charged membrane-impermeant osmolytes termed "Donnan effectors". "Effector” alludes to the passive effects membrane-impermeant ions exert on the transmembrane distributions of membrane-permeant ions (principally Cl^-^, K^+^ and Na^+^) and water. To reliably contain their indispensable, mostly anionic, Donnan effectors, animal cell plasma membranes require a 3Na^+^/2K^+^-ATPase. Operating continually at rates dependent on [Na^+^]_in_ and [K^+^]_ext_, this evolutionarily ancient electrogenic “sodium-pump” (Stein, 2002; Gadsby et al., 2012; Morrill et al., 2016; Kay, 2017; Shahnazari al., 2022) counter-balances the steady net transmembrane influx of Na^+^ and efflux of K^+^ through cation leak pathways ("P_Na,_ P_K_"). At steady-state ("rest"), the cation influx and efflux is balanced, and so too is the influx and efflux of permeant anions (mostly Cl^-^) across the anion leak pathway, P_Cl_ (Jentsch and Pusch, 2018). Animal cells are constrained thermodynamically to maintain transmembrane osmo-balance and constrained electrostatically to maintain charge balance among cytoplasmic anions and cations (Donnan effectors, Cl^-^, K^+^, Na^+^ and any other permeant ions). Except for experiencing concentration changes when a cell is osmotically perturbed, cytoplasmic Donnan effectors "do" nothing, yet it is these "trapped" ions that continually arbitrate how much H_2_O needs to leave or enter and how much transmembrane redistribution of permeant ions is required to restore steady-state. Cellular ion homeostasis, at its most basic, is this energy-dependent Pump-Leak/Donnan effector (P-L/D) feedback process (see schematic, Morris et al., 2022, their Fig. 2; Tosteson and Hoffman, 1960; Fraser and Huang, 2004; Kay, 2017; Lew and Rogers, 2026).

**Table 1.** Parameter values for the charge density (CD) models. Model values other than for IT-CD are from Morris et al (2022). Ion permeabilities (in units of μm^3^/s) are specific to the assigned cell area. Constants: F, Farady constant: 96485.33 Coul/mol; R, universal gas constant, 8.3144 J/mol/K; T, absoulte temperature, 310 K or 37 C; Specific membrane capacitance, 0.0.1 pF/μm^2^.

| **Model name** |  | **SM-CD** | **WD-CD** | **CN-CD** | **MN-CD** | **IT-CD** |
|---|---|---|---|---|---|---|
| **Assigned values for cellular characteristics** |  |  |  |  |  |  |
| C<sub>m</sub> | Membrane capacitance | 20 pF | 20 pF | 20 pF | 20 pF | 4.84 pF |
| SA<sub>0</sub> | Initial Surface Area of cell * | 2000 µm<sup>2</sup> | 2000 µm<sup>2</sup> | 2000 µm<sup>2</sup> | 2000 µm<sup>2</sup> | 483.6 µm<sup>2</sup> |
| Vol<sub>cell</sub> | Cell volume | 2000 µm<sup>3</sup> | 2000 µm<sup>3</sup> | 2000 µm<sup>3</sup> | 2072 µm<sup>3</sup> | 1000 µm<sup>3</sup> |
| P<sub>Na</sub> | Na<sup>+</sup> leak permeability | 0.3 µm<sup>3</sup>/s | 1.06 µm<sup>3</sup>/s | 2 µm<sup>3</sup>/s | 2 µm<sup>3</sup>/s | 0.39 µm<sup>3</sup>/s |
| P<sub>K</sub> | K<sup>+</sup> leak permeability | 10 µm<sup>3</sup>/s | 36.7 µm<sup>3</sup>/s | 20 µm<sup>3</sup>/s | 20 µm<sup>3</sup>/s | 4.84 µm<sup>3</sup>/s |
| P<sub>Cl</sub> | Cl<sup>-</sup> leak permeability | 30 µm<sup>3</sup>/s | 2.5 µm<sup>3</sup>/s | 2.5 µm<sup>3</sup>/s | 2.5 µm<sup>3</sup>/s | 0.60 µm<sup>3</sup>/s |
| P<sub>Na</sub>:P<sub>K</sub>:P<sub>Cl</sub> | Ratios of leak permeabilities | 0.03: 1: 3 | 0.03: 1: 0.07 | 0.1: 1: 0.125 | 0.1: 1: 0.125 | 0.08: 1: 0.125 |
| Pump-strength | Maximum ATP consumption rate | 566 amol/s | 566 amol/s | 566 amol/s | 566 amol/s | 136.9 amol/s |
| *I<sub>maxpump</sub>* | Maximal electrogenic I<sub>pump</sub> of 3Na<sup>+</sup>/2K<sup>+</sup> ATPase (“Q<sub>pump</sub>“ in Dijkstra et al. (2016) ) | 54.5 pA | 54.5 pA | 54.5 pA | 54.5 pA | 13.2 pA |
| *U<sub>KCl</sub>* | KCl co-transporter strength | 0 | 0 | 1.3 fmol/(V s) | 0 | 0 |
| *wfc*P<sub>H2O</sub> | Water filtration coefficient<br>(a “H<sub>2</sub>O permeability”) | 2 µm<sup>3</sup>/(s Pa) | 2 µm<sup>3</sup>/(s Pa) | 2 µm<sup>3</sup>/(s Pa) | 2 µm<sup>3</sup>/(s Pa) | 2×10<sup>-4</sup> µm<sup>3</sup>/(s Pa) |
| NAn<sup>-</sup> | Intracellular impermeant anion quantity | 299.2 fmol | 299.2 fmol | 296 fmol | 296 fmol | 143.3 fmol |
| **Fixed extracellular osmolytes** |  |  |  |  |  |  |
| [Na<sup>+</sup>]<sub>ext</sub> | Extracellular Na<sup>+</sup> concentration | 152 mM | 152 mM | 152 mM | 152 mM | 142 mM |
| [K<sup>+</sup>]<sub>ext</sub> | Extracellular K<sup>+</sup> concentration | 3 mM | 3 mM | 3 mM | 3 mM | 3 mM |
| [Cl<sup>-</sup>]<sub>ext</sub> | Extracellular Cl<sup>-</sup> concentration | 135 mM | 135 mM | 135 mM | 135 mM | 125 mM |
| [An<sup>-</sup>]<sub>ext</sub> | Extracellular impermeant anion concentration | 20 mM | 20 mM | 20 mM | 20 mM | 20 mM |
| [extose]<sub>ext</sub> | Extose (a neutral osmolyte) concentration | 0 | 0 | 0 | 0 | 40 mM ** |
| [Sol]<sub>ext</sub> | Total extracellular solute concentration | 310 mM | 310 mM | 310 mM | 310 mM | 330 mM ** |
| **Computed (CD approach) values for systems at “rest” (initial steady-state)** |  |  |  |  |  |  |
| [Sol]<sub>in</sub> | Total intracellular solute concentration | 310 mM | 310 mM | 310 mM | 310 mM | 330 mM |
| V<sub>m</sub> | Membrane potential | -86.0 mV | -86.0 mV | -65.5 mV | -64.3 mV | -69.6 mV |
| [Na<sup>+</sup>]<sub>in</sub> | Intracellular Na<sup>+</sup> concentration | 3.7 mM | 6.8 mM | 10 mM | 9.8 mM | 7.85 mM |
| [K<sup>+</sup>]<sub>in</sub> | Intracellular K<sup>+</sup> concentration | 151.3 mM | 148.2 mM | 145 mM | 145.2 mM | 144.6 mM |
| [Cl<sup>-</sup>]<sub>in</sub> | Intracellular Cl<sup>-</sup> concentration | 5.4 mM | 5.4 mM | 7 mM | 12.2 mM | 9.23mM |
| [An<sup>-</sup>]<sub>in</sub> | Intracellular impermeant anion concentration | 149.6 mM | 149.6 mM | 148 mM | 142.8 mM | 143.3 mM |
| [insidol]<sub>in</sub> | Insidol (a neutral osmolyte) concentration | 0 | 0 | 0 | 0 | 25mM *** |
| E<sub>Na</sub> | Na<sup>+</sup> Nernst potential | 99.2 mV | 82.9 mV | 72.6 mV | 73.1 mV | 77.3 mV |
| E<sub>K</sub> | K<sup>+</sup> Nernst potential | -104.7 mV | -104.2 mV | -103.6 mV | -103.6 mV | -103.5 mV |
| E<sub>Cl</sub> | Cl<sup>-</sup> Nernst potential | -86.0 mV | -86.0 mV | -79.0 mV | -64.3 mV | -69.6 mV |
| I<sub>NaLeak</sub> | Steady-state Na<sup>+</sup> leak current | -14.75 pA | -52.1 pA | -78.2 pA | -77.3 pA | -15.1 pA |
| I<sub>KLeak</sub> | Steady-state K<sup>+</sup> leak current | 9.83 pA | 34.7 pA | 49.1 pA | 51.5 pA | 10.1 pA |
| I<sub>ClLeak</sub> | Steady-state Cl<sup>-</sup> leak current | 0 | 0 | 3.1 pA | 0 | 0 |
| J<sub>KCl</sub> | Net neutral KCl co-transporter currents<sup>*#*</sup> | 0 | 0 | ±3.1 pA;K<sup>+</sup>/Cl<sup>--</sup> | 0 | 0 |
| ATP/s | Steady-state ATP consumption | 51.1 amol/s | 180.4 amol/s | 270.9 amol/s | 267.3 amol/s | 52.3 amol/s |

\* SA<sub>0</sub> is the resting cell area. But when IT-CD is osmotically perturbed, OA (Operational Area) as explained in the text.
\*\* When extose is removed (in mM quantities) from the extracellular milieu, [Sol]<sub>ext</sub> decreases by that amount.
\*\*\* 25,000 attomoles of insidol is supplied to IT-CD as a fixed quantity to yield an initial steady-state value of 25 mM.
\*#\* Neutral flux as K<sup>+</sup> and Cl<sup>-</sup> ions are both extruded, translating to equal magnitude positive I<sub>K</sub> and negative I<sub>Cl</sub> .

Elucidating this scenario just three years after the pump was discovered (Skou, 1957), Tosteson and Hoffman (1960) understandably, called it the Pump-Leak mechanism (Kay and Blaustein, 2019). However, because autonomous restoration of a perturbed cell to steady-state demands Pumps, Leaks ***and*** Donnan effectors, we use "P-L/D" process (or mechanism) (Morris et al., 2022). In a resting (=quiescent or steady-state) cell, this always-on ATP-consuming feedback process maintains steady-state values for: molar concentrations of cytoplasmic charged and neutral solutes ([ionsX]_in_,[neutral osmolytes]_in_), transmembrane voltage (V_m_), and cell volume (Vol_cell_). In a fixed external milieu, a cell with 1) working Pumps, 2) a collection of impermeant anions, NAn^-^ (*quantity,* N, and average valence both specified), 3) a specified *quantity* of neutral osmolytes (Nnosm), and 4) specified Leak values, P_Na_,P_K_,P_Cl_, will have a unique steady-state condition, {([ionsX]_in_,[nosm]_in_), V_m,_ Vol_cell_}. This multi-element steady-state is what constitutes "set-point" for the P-L/D feedback system (see also, **Methods**, "**Steady-state in P-L/D systems**"). Autonomously, after transient perturbations (involving H_2_O and/or permeable ions fluxes or metabolism-based NAn^-^ or Nnosm fluctuations), the passive and active P-L/D feedbacks restore cells to their set-point. Cells’ small quantities of impermeant cations could be included explicitly in the accounting, or, from a statistical/osmotic/charge-balance standpoint, treated as (1 impermeant cation + 1 impermeant anion) equals 2 impermeant neutral osmolytes. As **Figure 1** indicates, by modifying previous P-L/D models, we devise a toy P-L/D model that specifically includes neutral osmolytes, "insidol". They are imagined, in this case, as small sugar-like molecules that are sometimes rendered permeant via "insidol uniporters".

**Figure 1.**
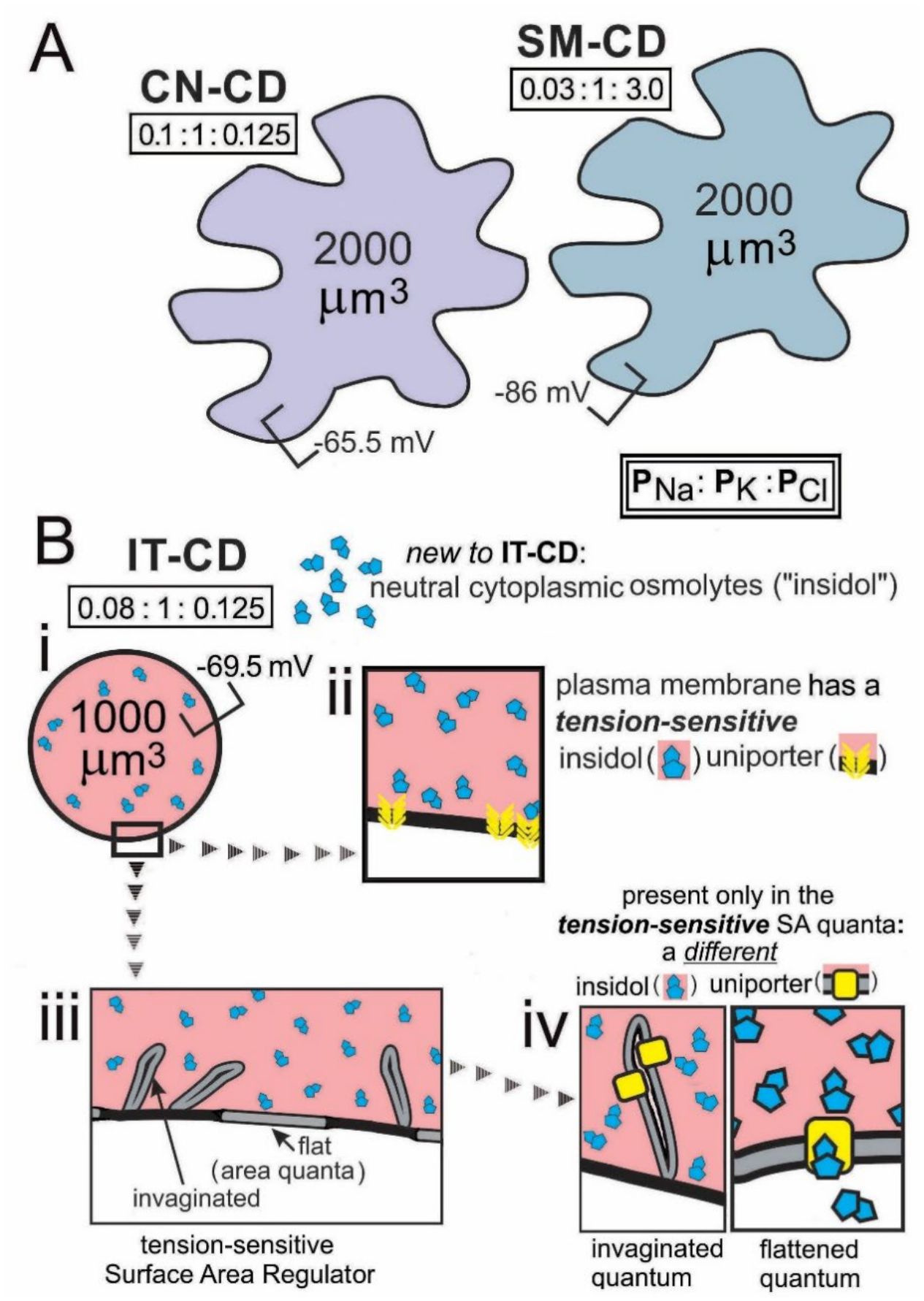
Overview of modeling approach. **A.** Previously developed **c**harge **d**ifference (**CD**) approach models, **C**ortical **N**euron (**CN-CD**) and **S**keletal **M**uscle (**SM-CD**) (Morris et al., 2022) are used to illustrate the inherent osmo-sensitivity of the **P**ump-**L**eak/**D**onnan effector (**P-L/D**) process. For CN-CD and SM-CD, membrane capacitance (C_m_), resting volume ({Vol_cell_}) and pumps are identical. Their different resting voltages ({V_m_}) reflect their cell-type specific ion permeability profile ratios, [[P_Na_:P_K_:P_Cl_]]. Throughout, “{..}” signifies the steady-state condition (e.g., “V_rest_”={V_m_}). **B. IT-CD** (**I**on and **T**ension homeostasis) is a smaller spherical CD approach P-L/D model devised to illustrate membrane tension-sensitive P-L/D regulatory responses to osmotic perturbations. Its cytoplasm (unlike CN-CD and SM-CD) includes neutral osmolytes (“insidol”). The external milieu includes “extose” (a different neutral osmolyte) whose removal/replacement yields strictly osmotic down-/up-shocks. Osmo-shocked **IT-CD_plain_** (**Model i**) serves as "control". Supplying IT-CD plasma membrane with **t**ension-**s**ensitive **i**nsidol **u**niporters yields **IT-CD_tsiu_** (**Model ii**). For **Model iii** (**IT-CD_tsSAR_** ), IT-CD_plain_ (**Model i**) is augmented with membrane quanta that participate in tension-sensitive trafficking. The cellular machinery required here is designated a "tension-sensitive Surface Area Regulator", **tsSAR**). **IT-CD_tsSAR_** performs membrane tension homeostasis: when down-shocked or up-shocked it autonomously alters its SA to avoid rupture tensions or membrane floppiness. For **Model iv**, the quanta are augmented with **c**onstitutively-**o**perative insidol **u**niporters (coiu), yielding **IT-CD_tsSAR+coiu_**. These uniporters are *not* tension-sensitive. Down-shocked **Models ii** and **iv** (**IT-CD_tsiu_** and **IT-CD_tsSAR+coiu_**) can both autonomously perform **R**egulatory **V**olume **D**ecrease (**RVD**). **Model iii** is capable of osmo-shock driven membrane tension homeostasis (alluded to as membrane tension buffering in the case of down-shock or imposed stretch).

**Figure 2.**
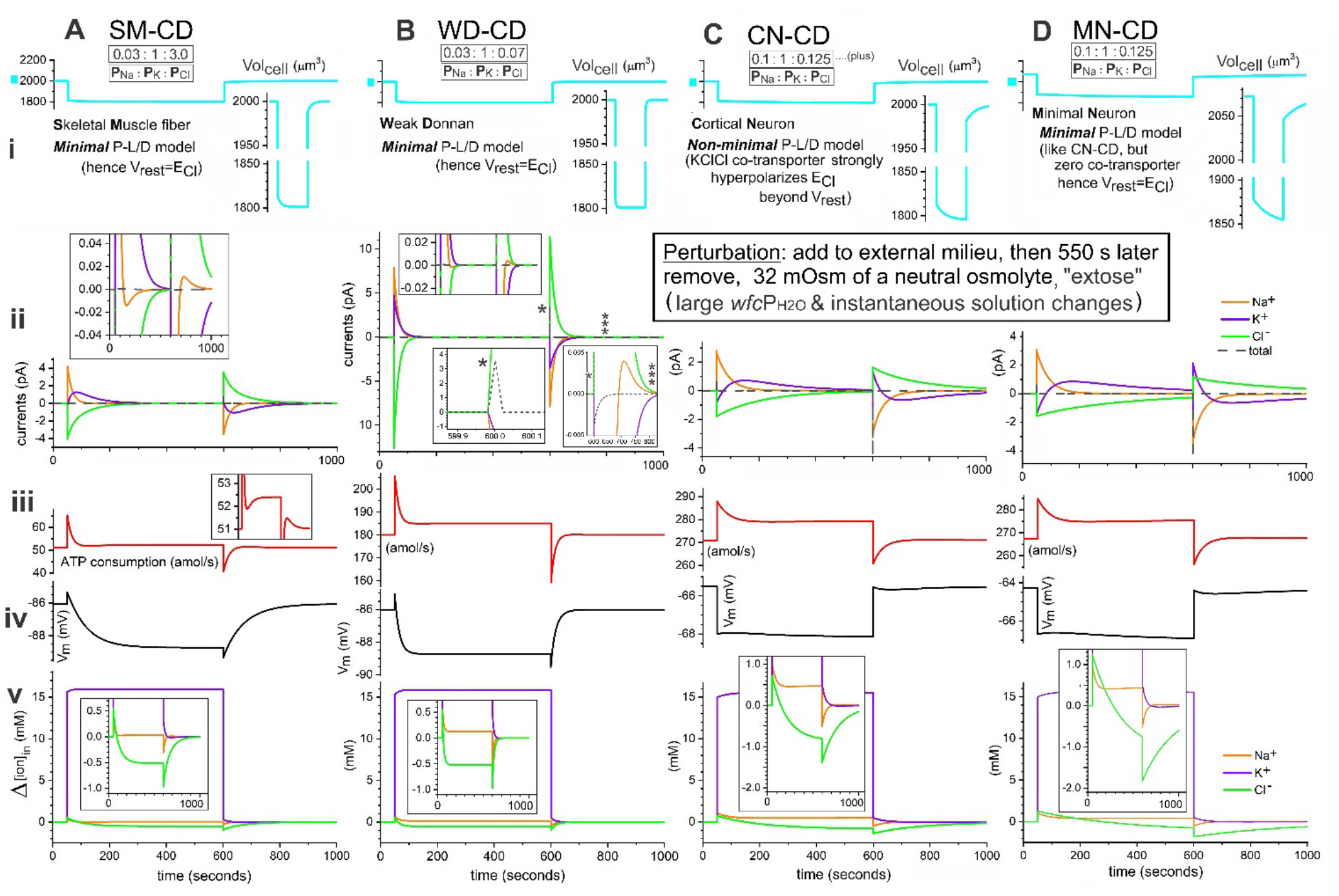
Osmo-adjustment in extant P-L/D models. Atop columns A-D is the model name, resting ion permeability profile ratio (PNa:PK:PCl; for absolute values see Table 1), and some model traits (Morris et al., (2022)). Panel i: Volcell(t) is step-like but see adjacent versions with compressed *X* and expanded *Y* axes. Panel ii: K^+^, Na^+^ and Cl^-^ current transients (via channels, the pump and, for CN-CD, a KCl-cotransporter) plus total current (dashed black lines). Itotal(t) in P-L/D systems adjusting to strictly osmotic perturbations appears negligible but at higher resolution Itotal(t) is seen to be non-zero until Cm is fully charged (or discharged, as appropriate) to {Vm}adjusted. For WD-CD, two insets show this for the down-shock transition (see asterisks in Bii; note scales). For this particular transition, IX(t) computed with a 0.0002 s time-step (instead of the usual 0.02 s time-step) is shown in supplemental **Figure S1A**. Panel iii: ATP consumption(t). Ipump(t), the hyperpolarizing current corresponding to electrogenic 3Na^+^out/2K^+^in-ATPase activity, is not shown, but is directly proportional to ATP consumption. Since Ipump and ATP-consumption increase with ↑[Na^+^]in (Eq. 5), ↓Volcell→↑ATP consumption (vice-versa for ↑Volcell). Panel iv: Vm(t); at up-shock (t=50 s) and down-shock (t=600 s), Itotal(t) (panel ii) polarity patterns are model-specific (hence, initial Vm(t) “blips” in SM-CD and WD-CD but not in CN-CD and MN-CD; supplemental **Figure S1B** shows the early part of the down-shock IX(t) and Vm(t) for CN-CD resolved using a smaller time-step). In all cases, in up-shocked cells, this resolves to a slowly decaying positive Itotal that hyperpolarizes Vm and vice-versa for down-shocked cells (illustrated by the slowly decaying negative Itotal, WD-CD inset, between single and triple asterisks). In the three minimal P-L/D models, {ECl}={Vm} so their hyperpolarized {Vm}adjusted will match a hyperpolarized {ECl}adjusted. For reference, Morris et al., (2022, their Fig. 4D) plot {Vm} as PNa:PK is varied (for SM-CD). Panel v: Δ[ionsX]in(t) for X=K^+^,Na^+^,Cl^-^, with insets for each. Model-specific Δ[K^+^]in, Δ[Cl*^-^*]_in_ and Δ[Na^+^]_in_ trajectories reflect different P_X_ profiles tuning the passive and active P-L/D processes in each model. Not plotted: Δ[An^-^]_in_(t), which is always directly proportion to ΔVol_cell_(t). At the +32 mM up-shock in each model, cytoplasmic Donnan effectors (An^-^_in_) concentrate by ∼16 mM (0.5 x 32 mM). If plotted, Δ[An^-^]_in_(t) would almost overlap the major cation, Δ[K^+^]_in_(t) (purple lines, panels v). As it contributes to cytoplasmic charge balance at the up-shock, I_K_ flows outward in SM-CD and WD-CD (purple, plots Aii and Bii), a small loss of K^+^ occurring even as [K^+^]_in_ increases from shrinkage. In CN-CD and MN-CD (purple, plots Cii and Dii) I_K_ is initially inward. For all models, P_K_>P_Na_ (see headers A,B,C,D). Though SM-CD and WD-CD have identical P_Na_:P_K_ and {V_m_}, their P_K_:P_Cl_ differ markedly as do all 3 absolute permeabilities (Table 1). WD-CD’s larger absolute P_Na_ and P_K_ yield larger K^+^ and Na^+^ fluxes (plots Aii vs Bii) thus faster osmo-adjustment. SM-CD’s exceptionally small absolute P_Na_ slows its osmo-adjustment but eventually {V_m_}_adjusted_ and the inferred {E_Cl_}_adjusted_ are the identical for SM-CD and WD-CD (Aiv,v vs Biv,v). For SM-CD, WD-CD, MN-CD (the minimal models; definition in Methods Box 2), P_Cl_-mediated osmo-adjustment of {[Cl^-^]_in_} (panel v) passively adheres to P-L/D thermodynamic and electrostatic constraints (i.e., “maintain osmotic balance, maintain cytoplasmic charge balance”). CN-CD is different because its osmo-adjusted {[Cl^-^]_in_} depends in part on secondary active Cl^-^ extrusion by a co-transporter ("KCl") that exploits the K^+^ gradient (thus {ATP consumption} for CN-CD>MN-CD). Overall, the large fixed NAn^-^ of all models dominates, yielding shrinkage-induced adjustments to [ionsX]_in_ characterized by small ↓{[Cl*^-^*]_in_}, small ↑{[Na^+^]_in_} with the latter causing ↑{ATP-consumption} (panel iii); osmo-adjustment by shrinking (but not swelling) cells incurs a small metabolic cost.

“Bio-engineered” feedback systems --including cellular ion homeostasis--differ from classic human-engineered feedback systems (e.g. thermostats) in the nature of their set-points and feedback processes. Operating "on repeat", a thermostat measures extant temperature, compares it against a chosen "set-point" temperature and performs feedback acts that minimize the difference. Not so for bio-engineered feedback systems; there intentional choices, measurements and actions do not pertain. A cell does not and cannot measure its Vol_cell_, V_m_ or its [solutes]_in_. It cannot choose preferred values for the elements of its set-point. Instead, P-L/D system set-points are emergent, having been “chosen” as “desirable” (adaptive) via the mindless algorithm of evolution. A biological feedback “device/process/system”, such as the P-L/D process of a particular cell-type, thereby converges autonomously towards a set-point that, only post-hoc, by virtue of having been advantageous to the organism, can be described as “chosen/selected/set”.

For a given cell in a particular external milieu, P-L/D set-point will be {[ionsX]_in_, [nosm]_in_ Vol_cell_, V_m_} (where curly brackets, {…}, signify "at steady-state". Note that "[ionsX]_in_" includes the permeant and impermeant ions. Mathematically/biophysically, a minimum (most basic) P-L/D feedback process (see Fraser and Huang, 2004; Morris et al., 2022) does not require neutral cytoplasmic osmolytes (“nosm”) but it smoothly accommodates them.

“K^+^ homeostasis”, “Cl^-^ homeostasis”, “Na^+^ homeostasis”, “osmotic homeostasis”, “cell volume/size homeostasis”, “water homeostasis”. Though commonly used, these terms do not allude to stand-alone (autonomous) feedback processes. Rather, as per **Axiom 1** (see **Box 1**, **Methods**), each highlights a particular element of the always-on P-L/D feedback process --cellular ion homeostasis. Intriguingly, one P-L/D set-point element left out of the above colloquial list is [An^-^]_in_; no-one, in other words, speaks of "Donnan effector homeostasis". Nevertheless, it is abundantly clear that NAn^-^ will vary (e.g., Stangherlin et al., 2021), and that when it does, the **Axiom 1** proviso (changing the value of one P-L/D element involves them all) applies. A Δ[An^-^]_in_ will elicit a Δ[Cl^-^]_in_ and a ΔVol_cell_ and so on. When NAn^-^ changes (quantity and/or average valence) with cell development, mitosis, metastasis, and perhaps most pervasively, circadian proteome variations, the resultant Δ[An^-^]_in_(t) will induce changes in all other P-L/D set-point elements, most notably Vol_cell_ (Fraser and Huang, 2004; Adar and Safran, 2020; Stangherlin et al., 2021; Rollin et al., 2023; Aminzare and Kay, 2024). Where any ΔVol_cell_ would be undesirable, it could be minimized by recruiting compensatory volume regulatory mechanisms (Stangherlin, 2023).

Disabling the pump shuts down the P-L/D process. When 3Na^+^/2K^+^-ATPase is deprived of ATP, as say, in traumatic brain injury, the result is treacherous cell swelling or “cytotoxic edema” (Rungta et al., 2015; Dijkstra et al., 2016; Morris et al., 2022). With only the passive P-L/D feedbacks operating, ion gradients dissipate, V_m_ depolarizes, cell swelling ensues: a cell "runs down" towards Gibbs-Donnan equilibrium. Rundown trajectory sets for non-excitable versions of models SM-CD and CN-CD (**Figure 1A**) detail this (Morris et al., 2022; their Fig 8), and show, too, “run-up" trajectories (restoration to the initial P-L/D steady-states upon restoration of pump activity).

For mechanical safety during minor stretch/swell incidents, most cells can rely on buffering from membrane folds adherent to the cytoskeleton (e.g., Groulx et al., 2006; Norman et al., 2010; Gauthier et al., 2011, 2012; Lavi et al., 2019; Sitarska and Diz-Muñoz, 2020; Roffay et al., 2021; Wu et al., 2025). For such membranes, it is, however, difficult to specify when/where/how much bilayer strain might occur. Work addressing volume regulation in dynamically spreading cells assumes that some plasma membrane regions experience strain sufficiently intense to contribute to regulatory mechano-osmotic feedbacks (Xie et al., 2018; Venkova et al., 2022). Here, for computational clarity, we model membrane mechanics in a spherical cell with no excess SA (compare **Figure 1A** vs **1Bi**), not an irregular-shaped adherent cell. With sphericity, the mechanical impacts of relatively small (thus physiologically plausible) osmo-perturbations will be felt by the membrane immediately and uniformly. Models here are all "zero-dimensional", meaning there is one cellular compartment with uniform membrane and cytoplasmic properties; this is appropriate for small cells that (unlike epithelial cells) are not functionally polarized.

A cell’s “resting ion permeability profile”, [[P_Na_:P_K_:P_Cl_]], plus any co-transporters, determines its balance of ion effluxes and influxes at steady-state. "P_X_" signifies a given population of ionX-permeant channels with some invariant, cell-type specific, average open probability. In **Figure 1A**, the permeability profiles of CN-CD (typical cortical neuron) and SM-CD (typical skeletal muscle fiber) realistically represent two physiological extremes (Morris et al., 2022, their Fig 2B; for absolute P_X_ values see **Table 1**). In neurons (P_K_ large, P_Na_ and P_Cl_ moderate and similar) steady-state is dominated by substantial cation (K^+^/Na^+^) fluxes that incur substantial steady-state pump-costs. In muscle fibers (P_Cl_ exceptionally large, P_K_ small, P_Na_ exceptionally small) steady-state is dominated by extremely large anion (Cl^-^) fluxes (passively balanced by NAn**^-^**) while very small K^+^/Na^+^ fluxes incur very small steady-state pump-costs.

But a cell’s normal steady-state will not always suit. Environmental (e.g., dilution/concentration of the external milieu), physiological (e.g., a hormone, ↑[K^+^]_ext_) and/or developmental changes (e.g., ↑g-actin or tubulin content, ΔP_K_) could elicit adjustment or regulation of a P-L/D set-point. **Adjustment** (**Axiom 1**) is the response of a fixed-machinery P-L/D system to a sustained perturbation (**Figures 2,3, 4** demonstrate osmo-adjustments). **Regulation** (**Axiom 2**) is trickier; to regulate, a cell responds to a perturbation or hormonal signal by altering its operative machinery. It could modify existing machinery or recruit novel machinery. Mechanistically, "recruitment" could be as simple as changing one system component (a ΔP_Na_ or a Δpump [Na^+^]_in_-sensitivity, as modeled for SM-CD in Morris et al., 2022; their Fig.7Ai,Bi and Fig. S2). Or, recruitment could be as elaborate as activation of, say, a dynamic complex like the "membrane tension-sensitive caveolin-1 interactome" (e.g. Martin et al., 2024). In this work, we model the osmo-mechanical recruitment of new machinery --"toy mechanisms"--to a "toy" P-L/D platform. The recruited machinery, though ultra-simplified mechanistically, is rigorously defined. The aim: via Charge Difference approach (CD) modeling (see **Methods)**, to generate P-L/D trajectory sets that detail how osmo-recruited regulatory machinery integrates seamlessly with a cell’s always-on P-L/D process.

**Figure 3.**
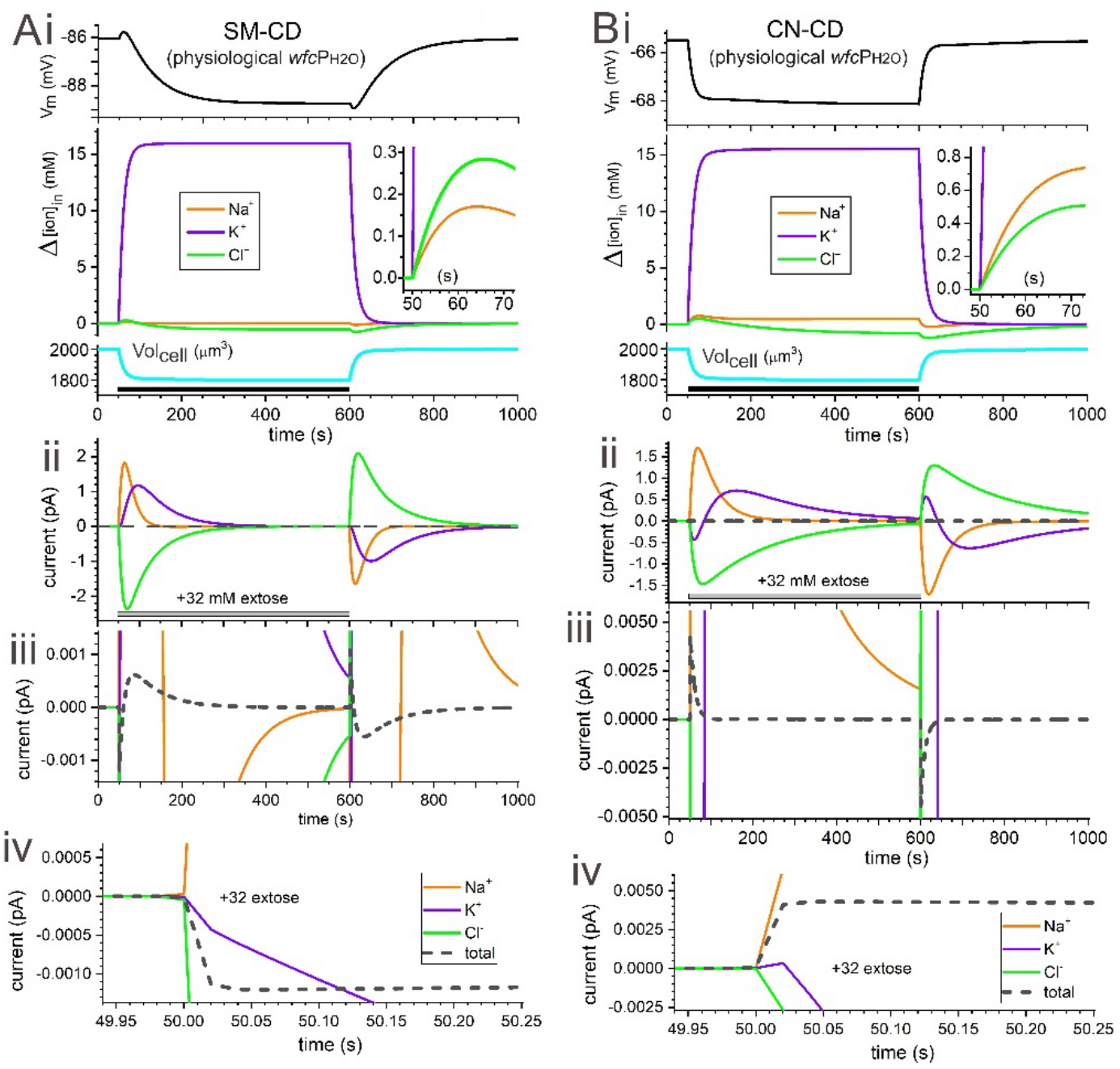
A more physiological value for *wfcPH*2O. The same instantaneous +32 extose osmo-perturbation (black bars) as in Figure 2 is used for (**A**) SM-CD and (**B**) CN-CD in which *wfc*P_H2O_ is 10,000-fold lower at 0.0002 µm^3^/s/Pa. Panels in **Ai** and **Bi** reveal slower initial swelling and shrinkage plus slower Δ[ionX]_in_ and V_m_ changes. Included in the attendant current trajectories (**Aii, Bii**) is the poorly-resolved I_total_(t). Replotted at higher current (**Aiii** and **Biii**) and time (**Aiv** and **Biv**) resolution emphasizes how the non-zero component of I_total_ charges/discharges C_m_, yielding the V_m_(t) of **Ai** and **Bi**. As for Figure 2, trajectories are computed for 1000 s using 0.02 s time-steps, so as **Aiv** and **Biv** (note time scale) show, currents are poorly resolved at the instantaneous perturbation (t=50 s); **Figure S1** shows these current trajectories well resolved at the perturbation if a much smaller computational time-step is used.

Previously, SM-CD and CN-CD (**Figure 1A**) were used (Morris et al., 2022) in connection with physiological and pathological stressors (extended action potential trains, pathological channel leaks, “anoxia”) but external osmo-stress was not considered. That is done here to illustrate simple osmo-**adjustment** of a cell’s P-L/D set-point (**Axiom 1**). For P-L/D osmo-**regulation** (**Axiom 2**) however, we turn to IT-CD (**Figure 1B**; defined in legend). Two IT-CD variants (**Figure 1Bii, iv**) perform autonomous regulatory volume decrease (RVD). Additionally, the **Figure 1Biii** and **Biv** variants are shown achieving autonomous membrane tension homeostasis (or buffering), and (during the course of RVD, for variant **Biv**) tension-sensitive surface area regulation.

RVD is a widespread and mechanistically diverse form of volume regulation triggered by exposure to a hypo-osmotic milieu (Stein, 2002; Hoffmann et al., 2009; Pedersen et al., 2013; Netti et al., 2024; Tscherner et al., 2021; Como et al., 2021; Yang et al., 2023; Krutzke et al., 2025). With RVD, downshock induced swelling spontaneously changes to shrinkage that brings a cell back toward its initial volume, with the swell-inducing (hypo-osmotic) milieu still there. To accomplish RVD, various cell-types reportedly employ volume- or osmo-sensitive anion or K^+^-channels (Fernandez-Fernandez, 2002; Kirkegaard et al., 2013; Strange, 2019; Okada, 2024), tension-sensitive channels (Michelucci and Catacuzzeno, 2024) or volume-sensitive membrane trafficking (Puffer et al., 2006; Ollivier et al., 2006; Andronic et al., 2015). Mechano-osmotic feedbacks (Venkova et al., 2022; Olver et al., 2024; Ni et al., 2024) in which cytoskeletal contractility modulates water and solute fluxes or mechanosensitive fluxes activate have been examined as possible means for achieving RVD.

Recently, having modeled aspects of their RVD data, Yurinskaya and Vereninov (2021) expressed the view that "the fundamental cellular system that determines not only the water and ionic balance of animal cells but also the electrochemical gradients of inorganic ions [across] the cell membrane, the membrane potential and the ion flux balance remain[s] in the shadows". Insofar as this applies, one impediment is a sparse and sometimes confusing lexicon. As indicated, K^+^, Cl^-^, Na^+^, water and volume "homeostasis" do not allude to stand-alone feedback processes, and "P-L/D" seems preferable to "P-L" because Donnan effectors are mandatory for the feedback system. The classic term, "double-Donnan effect" is a dated and mechanistically unspecific way to explain the pump’s homeostatic role. While a richer shared lexicon would be a boon, progress with modeling erythrocyte homeostasis (Rogers and Lew (2021), Lew (2025a,b) Lew and Rogers (2025, 2026) has been comprehensive, encompassing both healthy and sickled cells. There, a vast array of experimental observations tightly constrain model parameters.

CD-approach modeling has been used in connection with quiescent and non-quiescent excitable cells, some with leaks and pumps for Ca^2+^ and H^+^ (Fraser and Huang, 2004; Fraser et al 2011; Cha and Noma, 2012; Dijkstra et al., 2016; Düsterwald et al., 2018; Morris et al., 2022; Singh et al., 2019). The homeostasis/physiology of vascular plants’ crucial guard cells is addressed in the computational platform, "OnGuard" (Hills et al., 2017; Blatt et al., 2022; Shafaque et al., 2020; Silva-Alvim et al., 2026) which originates from the same group who made the code for erythrocyte cell physiology available (Rogers and Lew, 2021).

Here, we detail the workings of a cellular ion homeostasis modeling tool used successfully in our hands with both excitable (Morris et al., 2022) and non-excitable (here) cells. The intent is for others to play with then modify the platform, re-parameterizing as appropriate for their cells of interest. Codes for all the models used here are available as “PLDmechCD” (for "P-L/D mechanism, Charge Difference approach") in the GitHub repository https://github.com/BelaJoos/Cellular-ion-homeostasis-PLDmechCD. The codes for the cell models (Morris et al., 2022) alluded to in **Figure 1A** are available in ModelDB at https://modeldb.science/2041697 “Cellular ion homeostasis: the Pump-Leak/Donnan mechanism”.

Aspects of RVD and related phenomena (e.g., regulatory volume increase, iso-osmotic volume regulation) have been modeled previously (e.g., non-erythrocytes cases include Hernandez and Cristina, 1998; Yurinskaya and Vereninov, 2021; Aminzare and Kay, 2024; Olver et al., 2024; Venkova et al., 2022; Adar, 2025) but not with a focus on the continuous cross-talk between the always-on P-L/D process and the autonomous regulatory processes, as made evident through the CD approach’s simultaneous trajectory sets.

Detailed exemplars are modeled for the autonomous onset and accomplishment of: **a)** membrane tension homeostasis via machinery cartooned in **Figure 1Biii**, and **b)** RVD, envisaged here in two distinct ways (see **Figure 1Bii, iv**), one requiring only tension-sensitive membrane transporter as a path for osmolyte efflux, and one that modifies the **Figure 1Biii** machinery. The **Methods** section starts in **Box 1**, with **Axioms** regarding P-L/D steady-states. **Box 2** provides some definitions and term clarifications, while **Box 3** lists abbreviations and specialty terms used here.

To monitor P-L/D feedbacks as cell swelling recruits osmo-regulatory machinery, we devised the toy P-L/D model, **IT-CD** (**Model i** in **Figure 1B**). Its regulatory mechanisms alter no ion permeabilities. Its cytosol includes “insidol” (a neutral osmolyte not present externally). For RVD, we conceive two different IT-CD variants (**Model ii** and **Model iv**, **Figure 1B**) that can mechanically elicit insidol efflux across insidol-specific uniporters ("insidol uniporters" not “insidol channels” since a pore permeant to small neutral osmolytes would likely pass ions (e.g., Kostritskaia et al., 2024)). Two of the IT-CD variants (**Model iii** and **Model iv** in **Figure 1B**) make use of rudimentary tension-sensitive membrane trafficking. **Model iii**, developed as step towards **Model iv,** achieves a rudimentary form of membrane tension homeostasis.

Previously we used the simultaneously calculated all-elements trajectories of CD approach modeling to clarify why muscle fibers survive hours of anoxia while neurons die in minutes (Morris et al., 2022). Here, the simultaneous trajectories of IT-CD variants clarify how membrane mechanics and appropriate machinery, interacting continually with the P-L/D system, can give rise to autonomous membrane tension homeostasis, to surface area regulation, and to osmo-regulation. These continual interactions are the "cross-talk" alluded to by Venkova et al. (2022). Because all ion fluxes are simultaneously tracked, the "separation of ionic time-scales" during volume regulation, an issue examined by Adar (2025), for example, is directly evident in the RVD dynamics of IT-CD variants. The malleability of IT-CD illustrates that furnishing any cell-appropriate CD-approach P-L/D platform with increasingly realistic (biophysically, biochemically) descriptors of regulatory machinery should be fruitful. Though it remains unsettled how animal cells’ near-ubiquitous volume-regulated anion channels detect cell swelling (Jentsch, 2016; Strange et al., 2019; Sawicka and Dutzler, 2022; Kern et al., 2023; Okada, 2024); incorporating existing findings into CD approach models might provide insights. IT-CD is spherical, but for cells that detect osmo-perturbations via cytoplasmic dilution, not membrane tension, this simplification would be unnecessary. Even adherent cells, with their non-uniform cyto-geometry, non-uniform membrane mechanics and non-uniform flux properties (e.g; Venkova et al., 2022; Roffay et al., 2021; Adar and Safran, 2020; Adar et al., 2023) could be approximated via zero-dimensional CD approach P-L/D models, provided the external milieus at adherent and non-adherent surfaces are the same at steady-state.

## Methods

**Box 1.** P-L/D SET-POINT AXIOMS

**Axiom 1. Set-point adjustment:** Animal cells use the always-on Pump-Leak/Donnan (P-L/D) feedback mechanism to achieve cellular ion homeostasis. It keeps resting cells at their ion homeostatic set-point, a unique set of steady-state values, {[ionsX]_in_,[nosm]_in_,Vol_cell_,V_m_}. Here, "{..,…,…}" signifies "at steady-state" and “nosm”=neutral osmolytes. P-L/D feedback process set-points are actually set-“*sets*”. After **transient** perturbations (e.g., Δosmotic pressure, Δions, action potentials) P-L/D systems autonomously reconverge on this set-point. With **sustained** perturbations, systems autonomously converge on ADJUSTED set-points, i.e., {[ionsX]_in,_[nosm]_in_,Vol_cell_,V_m_}_adjusted_ (in which each set-point element will differ from its initial value).

**Axiom 2. Set-point regulation:** P-L/D set-point regulation occurs when a perturbation ( e.g., Δosmotic pressure, a hormonal signal) recruits (activates/engages) *previously quiescent or absent machinery* whose actions or presence interacts with the always-on P-L/D system. The now-altered P-L/D system autonomously converges on a novel (i.e., REGULATED) set-point, {[ionsX]_in,_[nosm]_in_,Vol_cell_,V_m_}_regulated_ (in which each set-point element may differ from its initial value).

**Axiom 3. Multiple co-active feedbacks**: Concurrent with the always-on P-L/D process, other energy-consuming feedback processes may impinge on cellular ion homeostasis. Co-active processes could involve H^+^ and Ca^2+^ pumps with their relevant plasma membrane permeability pathways and cortical cytoskeleton contractile machinery (Rogers and Lew, 2021; Lew, 2025; Eaton et al., 2021; Wang et al., 2021; Venkova et al., 2021). The elements of co-active feedback processes would then be included in set-point: to the basic {ionsX]_in_,[nosm]_in_,Vol_cell_,V_m_} could be added {[H^+^]_in_}, {[Ca^2+^]_in_}, {Laplace pressure} as appropriate and any set-point adjustments and regulation would encompass these elements. While the P-L/D process is "primary" (3Na+/2K+-ATPase activity is mandatory for cell viability), ATP-expenditures for co-active feedback processes could, potentially, exceed "Na/K-pump" costs.

**Caveat 1)** Cells with oscillatory steady-states (e.g., cardiomyocytes, as modeled by Cha and Noma (2012)) will have oscillatory (limit cycle) P-L/D set-points, {[ionsX]_in_(t),[nosm]_in_(t),Vol_cell_(t),V_m_(t), *etc..*} *as* per **Axioms 3**.

**Caveat 2)** These steady-state axioms assume a plasma membrane barrier enclosing fixed quantities of Donnan effectors (of a given average valency) and of neutral osmolytes; these axioms do not address the issue of osmotically-excluded volumes enclosed by the plasma membrane (see Guttman et al., 1995; Roffay et al., 2021). Cells’ smallish quantities of impermeant cations could be regarded, from a statistical/osmotic point of view, as (1 impermeant cation + 1 impermeant anion) = (2 neutral osmolytes).

**Caveat 3)** These axioms apply to “zero-dimensional” (single cytoplasmic compartment and uniform membrane properties). For ion homeostasis in structurally diverse cell-systems (e.g., epithelial cells, myelinated neurons, auditory hair cells, electrocytes), the P-L/D process would need to be modeled (at least) one-dimensionally, with set-points pertaining to (at least) two defined regions (Morris, Li & Joos, in preparation).

**Box 2. Terminology, perturbations, cause and effect**

Cells do not have stand-alone homeostatic processes for K^+^, Na^+^, Cl^-^, An^-^, V_m_, Vol_cell_ or H_2_O. Their always-on P-L/D feedback process concurrently handles "cellular *ion/voltage/volume* homeostasis" which can, by convention, be shortened to "cellular *ion* homeostasis".

As previously defined (Morris et al., 2022), at ion permeability profile extremes, the steady-states of P-L/D systems can be Pump-Leak dominated versus Donnan dominated (as in neurons versus skeletal muscle fibers), and, can be defined according to the absence or presence of secondary active ion transporters as "minimal" or "non-minimal".

"Osmo-*adjustment*" is formally defined in **Axiom 1** but the terms "osmo-regulation" and "volume regulation" have somewhat loose, interchangeable usage. "Osmo-*regulation*" would, ideally, allude to the responses observed when a strictly osmotic perturbation elicits a change in system "machinery", as per **Axiom 2**. "Regulatory volume decrease" (RVD) exemplifies osmo-regulation. The term "volume regulation" simply focuses attention on the "Vol_cell_" facet of a cell’s multi-faceted response to a perturbation that recruit regulatory machinery. The perturbation in question could be osmotic (as with RVD) or it could be non-osmotic (e.g., hormonal up- or down-regulation of P-L/D interacting machinery, e.g., a co-transporter).

Making external milieu perturbations "strictly osmotic" or "strictly ionic" is preferable, when possible. The former would involve addition or subtraction of neutral osmolytes from the milieu, not dilution with distilled water or addition of, say, NaCl. Strictly ionic perturbations could involve substituting, for example, some external NaCl with, as appropriate, Sodium Isothionate or Choline Chloride. Using “osmo-ionic" perturbations to elicit "osmo/volume/ion-regulatory" responses complicates cause-and-effect issues and terminology in this arena. Aqueous dilution occurs routinely in native settings but constitutes a complex perturbation. Where experimentally feasible, strictly osmotic perturbations are preferable for mechanistic probing of osmoregulatory processes.

Throughout, curly brackets signify steady-state values (**Axioms 1-3**), with subscripts added where this is informative. For example, the trajectory Vol_cell_(t) converges, at steady-state, on {Vol_cell_} in a system whose set-point is {[ionsX]_in,_[nosm]_in_,Vol _cell_,V_m_}. To either the steady-state itself or any of its elements could be appended, a subscript, as say, {Vol_cell_}_regulated_ or {Vol_cell_}_adjusted+15mMextose_.

To facilitate typed and spoken discussion of modeled P-L/D related processes, we never overlap super- and subscripts and we mostly name parameters with shortened words (not single letters, Greek letters, obscure symbols); thus, "Vol_cell_, wfcP_H2O_, Prob_active_, [Sol]_ext_ " and not, say, "L, W, V, Ƿ,ᴟ".

**BOX 3. Abbreviations and terms in the text**

**CD --C**harge **D**ifference --computational approach for tracking the P-L/D process trajectories in cells that have been perturbed from a steady-state

**CD** approach models used:

**SM-CD** --skeletal muscle CD

**WD-CD** --counterfactual SM-CD "mimic" with **W**eak **D**onnan effector impact on steady-state ion fluxes

**CN-CD** --**C**ortical **N**euron CD

**MN-CD** --**M**inimal **N**euron CD -like CN-CD except no cotransporter, making it a minimal P-L/D system

**IT-CD** --**I**on and **Tension** homeostasis CD (thence **IT-CD_plain_** --**Model i**) **tsiu** --**tension-sensitive i**nsidol **u**niporter………………(thence **IT-CD_tsiu_** --**Model ii**) **tsSAR** --**t**ension-**s**ensitive **S**urface **A**rea **R**egulator…(thence **IT-CD_tsSAR_** --**Model iii**)

**coiu** --**c**onstituitively **o**perative **i**nisidol **u**niporter..(thence **IT-CD_tsSAR+coiu_** --**Model iv**)

**P_insidol*Max*_** (re **Model ii**) plasma membrane permeability to insidol when 100% of tsius are activated (i.e. **Prob_active_**=1)

**P_insidol,*Qm*_** and **A*_Qm_*** (re **Model iv**) permeability of a flattened membrane quantum of area A*_Qm_* to insidol

**extose** --neutral osmolyte exclusively in the external milieu

**insidol** --neutral osmolyte exclusive to the cytoplasm (substrate for insidol uniporters)

***wfc*P_H2O_** --membrane’s water filtration coefficient, a kind of "water permeability" **P_Na_, P_K_, P_Cl_** --membrane "Leak" permeability coefficients for the indicated ions **[Sol]_in_** and **[Sol]_ext_** --total internal and external osmolyte concentration, respectively **[An^-^]_in_** --concentration of cytoplasmic Donnan effectors (average valence -1)

**NAn^-^** --quantity and average valence (here, -1) of a cell’s Donnan effectors

**[nosm]_in_** --concentration of cytoplasmic neutral osmolytes

**Nnosm** --quantity of a cell’s neutral osmolytes

**ATP consumption --** rate of [Na^+^]_in_-dependent ATP use by "the pump" (3Na^+^/2K^+^-ATPase)

**I_total_(t)** --transmembrane current trajectory for all ion pathways ("Leaks", Pump, co-transporters)

**SA_0_** --initial ("resting") **S**urface **A**rea of a cell

**OA** --**O**perational **A**rea (the prevailing surface area of a cell’s membrane)

**PSA** --**P**erfect **S**phere **A**rea (the area of any volume, Vol_cell_, in the form of a sphere)

**{parameter}** or **{parameter}_initial_** --steady-state value before/after a transient perturbation

**{parameter}_adusted,otherinfo_** --steady-state value after a sustained perturbation

**{parameter}_regulated,otherinfo_** --steady-state value in system with altered "machinery"

### Overview of the Charge Difference (CD) approach

CD approach modeling enables simultaneous computation of all facets of cellular ion homeostasis (Fraser and Huang, 2004; 2007). It is used here with refinements (explained previously (Morris et al., 2021)) that enhance computational stability; see too, Djikstra et al. (2014); Kay (2017); Rogers and Lew, 2021). A CD model specifies: membrane capacitance, C_m_ (thence cell surface area, SA), a water filtration co-efficient (“permeability”), *wfc*P_H2O_, a quantity (NAn^-^) of impermeant cytoplasmic anions (An^-^_in_) (i.e., anionic Donnan effectors) of a specified average valence, and a quantity (Nnosm) of impermeant neutral osmolytes. Permeant cations and anions "leak" across channels, P_K,_ P_Na,_ P_Cl_ (P_X_ signifies the permeability of the plasma membrane to ion X through “resting” or “always-open” channels selective for ion X; P_Cl_ may be used by membrane-permeant anions in addition to Cl^-^ and P_K_ and P_Na_ could allude to one channel species permeant to both cations). CD modeling tracks, ion by ion, channel permeation events plus every ion transiting via the electrogenic 3Na^+^/2K^+^-ATPase pump (at rates dependent on Michaelis-Menten kinetics, specified for [Na^+^]_in_ and [K^+^]_ext_; if, as in modeling here, [K^+^]_ext_ is fixed, [Na^+^]_in_ determines the pump rate). All ions and neutral osmolytes transiting the membrane via transporters are also tracked individually. While pumping actively counter-balances the continual transmembrane leakage of K^+^ and Na^+^, passively balanced transmembrane influx/efflux of permeant anions in the presence of impermeant cytoplasmic anions (Donnan effectors; An^-^_in_) constrains the system to establish transmembrane osmo-balance and cytoplasmic charge balance (see Morris et al., 2022, their Fig. 2A). These active and passive feedbacks create the dynamic energy-consuming P-L/D steady-state (“rest” state), a far-from-equilibrium condition. Conceptually, the system’s combined osmotic and electrochemical potential energies can be encapsulated as the difference between a P-L/D system’s collection of set-point values, and the corresponding collection of values at Gibbs-Donnan equilibrium.

Here, strictly osmotic perturbations away from steady-state (up- and/or down-shocks) are imposed instantaneously on the cell systems depicted in **Figure 1**. SM-CD, WD-CD, CN-CD and MN-CD (see **Box 3**) have been described previously (Morris et al., 2022). IT-CD, introduced here, is a minimal P-L/D system. Assigned parameters values and calculated steady-state values for all models are listed in **Table 1**. Since the excitability of SM-CD, WD-CD, CN-CD and MN-CD is avoided here (by operating at hyperpolarized membrane potentials), parameters pertaining to excitability are not included (but are found in Morris et al., 2022). To facilitate computations related to strain-activation of membrane proteins and tension-sensitive surface area regulation, IT-CD is assigned a smaller {Vol_cell_} than SM-CD and CN-CD and is set to be spherical at steady-state so that any osmotic pressure change subjects the membrane to strain or floppiness (for down-shocks and up-shocks respectively).

### Computational methods

As set out in Morris et al. (2022) P-L/D models are solved using the Charge Difference (CD) approach originally proposed by Fraser and Huang (2004,2007). Calculations involved solving sets of first order differential equations using Python with the ordinary differential equation solver *odeint*.

### Electrodiffusive leaks modeled with Goldman-Hodgkin-Katz (GHK) formulation

Ion currents via P_Na_, P_K_, P_Cl_ are modeled with the Goldman-Hodgkin-Katz (GHK) flux equation (Hille, 2001)

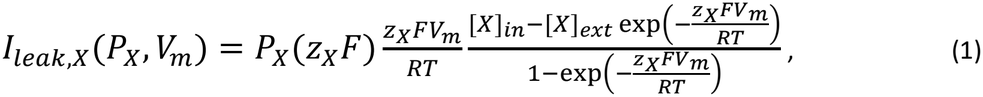

where P_X_ is the leak permeability for X, *V*_m_ the transmembrane potential = V_in_ – V_ext_, z_X_ the valence of X, and [X]_in_ and [X]_ext_ the intra- and extra-cellular concentrations respectively of X. Consistent with the above equation, each I_X_=0 when V_m_=E_X_ (the Nernst equilibrium potential of ion X)

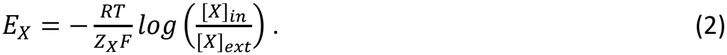

When (*V – E_X_*) > 0, current flow is defined as outward, and when < 0, inward; for positive ions (e.g., Na^+^, K^+^) currents and ions flow in the same direction, and for negative ions (e.g., Cl^-^), in the opposite direction.

### Electrogenic 3Na^+^/2K^+^ ATPase pump current (thence ATP consumption)

The 3Na^+^(out)/2K^+^(in) ATPase extrudes three Na^+^ for every two K^+^ taken up by, generating a net electric current

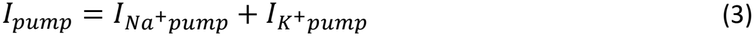

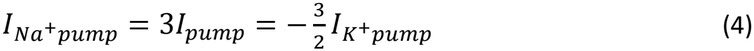

with the convention that outflowing current is positive. *I_pump_* is modeled here as in Hamada et al (2003)

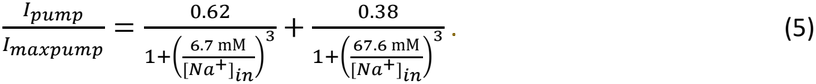

*I_pump_* is a hyperpolarizing outflow current that makes V_m_= V_in_ – V_ext_ more negative. *I_maxpump_* is the pump density or pump-strength. We retain the Hamada et al. (2003) Michaelis-Menten coefficients (given in mM in Eq. 5) and their formulation which is appropriate for models that assume an invariant extracellular solution; it depicts the pump’s two intracellular Na^+^-binding sites (with ∼10-fold different affinities) but, since [K^+^]_ext_ is fixed, it has no term for the extracellular K^+^*-*binding site. Changing the Michaelis-Menten coefficients changes a P-L/D system’s set-point, as illustrated for SM-CD by Morris et al. (2022); their Supplementary Fig. 2E, which emphasizes the impact on {[Na^+^]_in_}.

### Steady-state in Pump-Leak/Donnan systems

The P-L/D process autonomously drives the cell towards a steady-state determined by the following constraints: **(i) cytoplasmic charge balance**, wherein inward Na^+^ leak equals the Na^+^ actively pumped outward, and outward K^+^ leak equals the K^+^ pumped in while the rate of influx and efflux of permeant anions (only Cl^-^ in the present models) passively balances, consistent with the cell having an invariant quantity of impermeant anions (Donnan effectors), NAn^-^ **(ii) osmotic balance**, wherein, since animal cells cannot sustain osmotic pressures, any inequality in the total intra/extracellular osmolyte concentration engenders a H_2_O flow till osmotic balance is restored.

### The P-L/D process sets {V_m_} and {Vol_cell_} and {[ionX]_in_}

Because CD approach modeling tracks the absolute number of ions flowing across the cell membrane (of capacitance C_m_) no differential equation is needed for V_m_. Instead, as detailed previously (see Morris et al., 2022, Materials and Methods), an accounting equation is used, made simple because the “infinite” volume extracellular space is kept neutral.

V*_m_*, which provides the driving forces for the Na^+^ and K^+^ leaks, comes to its steady-state value, {V_m_}, when

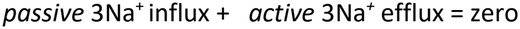

AND

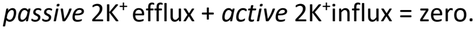

(in non-minimal systems, the passive fluxes include those across co-transporters). The steady-state {V_m_} (=" V_rest_") is determined by the P_Na_ and P_K_ values, varying monotonically with the ratio P_Na_: P_K_ (see Fig. 4D in Morris et al, 2022); the more P_K_ dominates, the more hyperpolarized the {V_m_} value. The P_Na_ : P_K_ ratio not only determines the {[Na^+^]_in_} and {[K^+^]_in_} but plays a key role in determining {[Cl^-^]} and {[An^-^]_in_} as discussed below.

**Figure 4.**
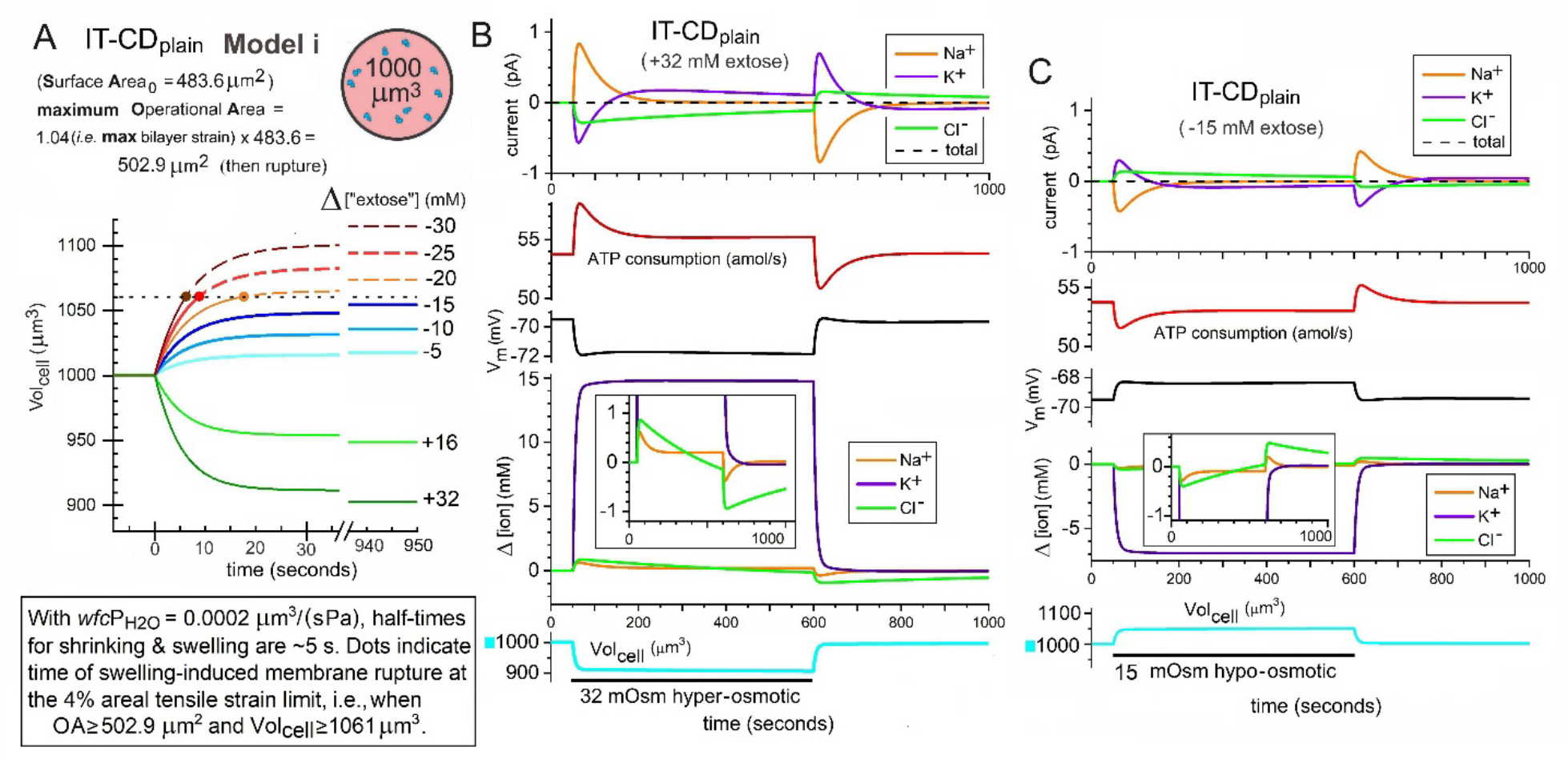
Osmo-adjustment of IT-CD_plain_. (**A**) Vol_cell_(t) during up- or down-shocks (at t = 0 s addition or removal of extose as labelled) sustained for 950 s. Based on a 4% areal tensile strain limit, rupture would occur at the dots (Vol_cell_ =1061 µm^3^); the continuing dashed lines indicate Vol_cell_(t) if membrane area had not elastic limit. (**B,C**) P-L/D adjustment trajectories for IT-CD_plain_ perturbed reversibly (between 50 s and 600 s) by +32 mM extose or -15 mM extose.

Whenever a cell experiences a net water influx, it swells at a rate (J_H2O_) that depends on the transmembrane osmotic gradient and, *wfc*P_H2O_, the effective membrane water filtration coefficient (a measure of "water permeability").

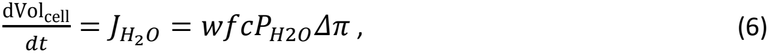

where the osmotic pressure *Δπ* = *RT*([*Sol*]*_in_* − [*Sol*]*_ext_*), with [*Sol*]*_in_* and [*Sol*]*_ext_* the total concentrations of intra- and extracellular solutes respectively.

Impermeant anions, An^-^_in_, are pivotal in setting {Vol_cell_}. Since NAn^-^_in_, the total quantity of An^-^_in_, is fixed, {Vol_cell_} will depend upon {[An^-^]_in_},

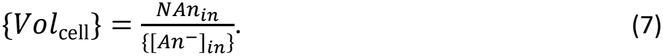

Two conditions determine {[An^-^]_in_}: the transmembrane charge imbalance associated with {V_m_} and the total solute concentration required for osmotic balance.

Concerning the first, a negative transmembrane voltage {V_m_}, typically on the order of 0.1 V, indicates that there will be a small cytoplasmic excess of negative charge, {*Δc*}, given by:

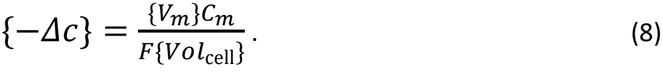

where *C_m_* is the total membrane capacitance of the cell, and *F* is Faraday’s constant (moles/Coulomb for a singly charged ion). The tiny excess of anions (−*Δc*) is given by:

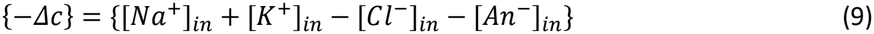

This is the first condition determining {[An^-^]_in_}. For IT-CD the {-Δc} value (at {V_m_} = -69.6 mV) is 0.0035 mM. As is typical for any cell, this concentration is far smaller than that of any of the ions, each of the order of 10 to 100 mM. For this reason, cytoplasm is generally considered to be electroneutral (e.g., Kay 2017).

The osmotic balance condition provides the other determinant for {[*An*^−^]*_in_*} :

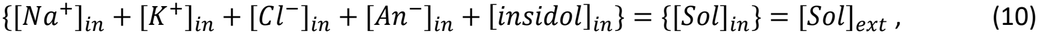

where [Sol]_In_ and [Sol]_ext_ are defined below **Eq. 6**. We have now all the information needed to determine both {[An^-^]_in_ } and {Vol_cell_} . Using **Eq. 9** and **Eq. 10** we can write

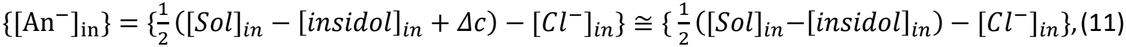

And combining **Eq. 7** and **Eq. 11** we get:

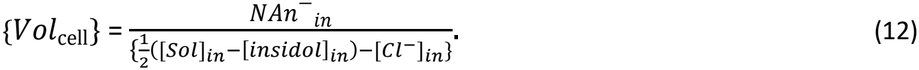

This is valid for all models, since it is based on charge balance and osmotic balance.

If Cl^-^ transport is purely passive (i.e., no secondary active transport) as for the minimal models considered here (including IT-CD), then, {V_m_} equals E_Cl_, which can be expressed as

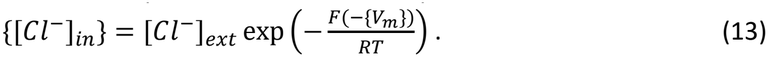

Substituting **Eq. 13** into **Eq. 12**, we see that {Vol_cell_} can be directly expressed as a function of V_m_. For instance, if P_Na_:P_K_ is made smaller, {V_m_} will hyperpolarize and Vol_cell_ will increase (this assumes a fixed NAn^-^_in_).

### Giving IT-CD_plain_ a particular {[insidol]_in_} value

IT-CD’s initial insidol value was set at 25 mM insidol as follows: with the normal external solution for IT-CD modeling chosen, IT-CD (with its chosen P_X_, C_m_ and pump values) was given a quantity of insidol molecules (i.e., 25,000 attomoles) appropriate to achieve 25 mM in 1000 µm^3^ (1 picoliter) plus a quantity, NAn^-^_in_, of impermeant anions (starting at ∼1/2 the MN-CD quantity, since {Vol_cell_}_IT-CD_ is to be 1000 µm^3^, not 2000 µm^3^). The P-L/D process autonomously adjusts the transmembrane distributions of H_2_O and permeant ions and establishes a steady-state. As needed, NAn^-^_in_ is then iteratively altered till the system converges on {Vol_cell_}_IT-CD_=1000 µm^3^ at which point, IT-CD set-point is the set of steady-state values listed in **Table 1**.

### Converting *Ipump* into ATP consumption

In all the CD models the rate of ATP consumption (in amol/s) by the 3Na^+^/2K^+^ ATPase pump is used as a direct measure of the pump turnover rate. The consumption rate is given as

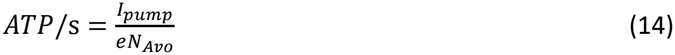

where *e* is the electronic charge (1.6 x 10^-19^Coul) and N_Avo_ is the Avogadro number. Accordingly, *I_pump_* of 1 pA is equivalent to an ATP consumption of 10.38 amol/s.

### KCl co-transporter

This cotransporter (at strength *U_KCl_*), present only in CN-CD, produces a flux, J_KCl_, given by

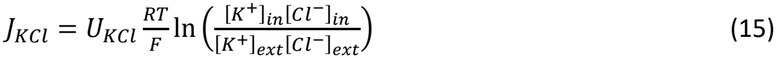

(see Eq. 9, Morris et al (2022)).

### Tension-sensitive insidol uniporters. Model ii, IT-CDtsiu (see text and Figures 1, 5, 6)

SA_0_ is the surface area of the plasma membrane in the resting cell (e.g., at initial steady-state in all IT-CD variants). The operational area (OA) is the actual cell area including strain. Where applicable (as in **Models iii** and **iv** but not **Model ii**), OA can also include surface area alterations related to membrane trafficking. In **Model ii** (where there is no membrane trafficking) we set ΔSA = OA – SA_0_, as the strain, where OA is the actual plasma membrane cell area and SA_0_ is the resting tension of the initial IT-CD_tsiu_ steady-state. The generally accepted observation (Olbrich et al., 2000; Rawicz et al., 2000; Fournier and Joós, 2003) is that the tensile strain limit of lipid bilayer membranes is 4% or more strain is lytic). = 0.04 (in other words 4% or 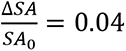

The tension-sensitive insidol uniporter (tsiu) opening probability is based on the Boltzmann of a two-state model with the tension energy growing quadratically with the strain, as expected in elasticity theory, with its midpoint at 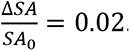

If Δ*SA* ≥ 0 :

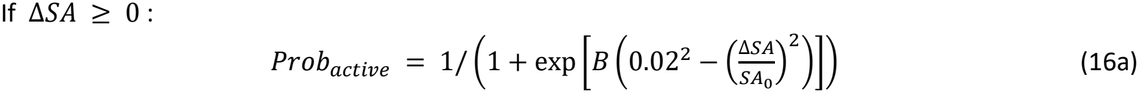

If Δ*SA* < 0 :

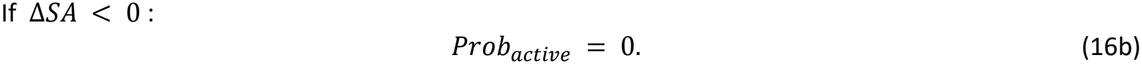

B is a measure of the steepness of the sigmoid. For the B value used, 5000, at 4% strain Prob_active_ = 0.998, and near 0% strain Prob_active_ = 0.119. There is a small Prob_active_ for the uniporters as soon as the membrane begins to stretch (other values: for 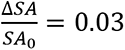, Prob_active_ = 0.92, and for 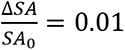, Prob_active_ = 0.18) (see **Figure 8xii**).

Insidol flux across an activated uniporter is purely diffusive:

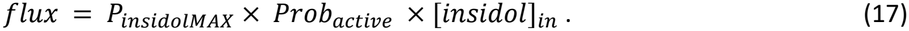

P_insidolMAX_ (µm^3^/s) is the cell’s insidol permeability with all uniporters activated. Since [insidol]_ext_ is zero, the concentration gradient is simply [insidol]_in_.

A useful quantity to monitor strain and excess area (especially when, as in **Models iii, iv,** there is membrane trafficking) is the Perfect Sphere Surface Area (PSA) which, as the name suggests, is the area of a sphere of volume Vol_cell_. When PSA > SA_0_, the membrane is under strain and OA = PSA. The strain depends on the total area of the unstretched membrane which could include extra membrane from trafficking. When PSA < OA, there is excess area (the membrane is floppy and unstrained) and OA – PSA gives the excess area.

### Membrane tension homeostasis (buffering). Model iii, IT-CD_tsSAR_ (see text and **Figures 1,7**)

As detailed in the appropriate text section, **Model iii** has 100 identical membrane trafficking quanta of a defined area (0.3 µm^3^). Initially, all are invaginated. In spherical IT-CD_tsSAR,_ as soon as Vol_cell_ increases (due to down-shock) membrane strain exceeds 0. Unlike in **Model ii**, the IT-CD_tsSAR_ response is modeled deterministically. Once strain in the plasma membrane ΔSA/SA_0_ reaches 0.02, one quantum (invagination) flattens, so strain drops (0.02 strain was arbitrarily chosen. Smaller values would provide greater safety). If Vol_cell_ continues increasing, strain again increases as PSA exceeds OA. When strain in the plasma membrane again reaches 0.02, another quantum flattens. In **Model iii** there is no insidol flux; water flow alone controls Vol_cell_(t). Upon up-shock to the normal osmotic milieu (replacement of the previously removed extose), shrinkage back towards normal Vol_cell_ commences. Whenever the resulting flaccidity permits, previously flattened trafficking quanta are retrieved (invaginated). Our model rule: a retrieval event occurs if OA reaches three quanta of membrane area beyond the "Perfect Sphere Area" (PSA) for the Vol_cell_ value at that point. This allows Vol_cell_ to shrink to its original value (set by NAn^-^_in_), but, given the retrieval criteria, two quanta typically remain un-retrieved (i.e., flattened). In **Model iv** (described in the next section discussed) by contrast, insidol flux through the flattened quanta makes it possible for the membrane to become sufficiently flaccid to reinvaginate all quanta.

In **Model iii and Model iv** calculations, the flattenings and retrievals of quanta are handled via separate computer codes because they have different criteria. Flattenings occur during Vol_cell_ increase and retrievals during Vol_cell_ decrease. A quantum flattens whenever strain ΔSA/SA_0_ reaches 0.02, whereas a retrieval requires an excess area equal to three quanta. The first code monitors swelling-induced increase of the membrane’s operational area (OA) whereas the second code is for the retrieval regime when tension is always zero. As Vol_cell_ decreases in this latter regime, the excess area i.e. flaccidity increases. It is defined as OA (initial membrane area plus the total area of flattened quanta) minus the perfect sphere area (PSA) corresponding to Vol_cell_. Logistically, for **Model iv** (autonomous RVD), inspection of the Vol_cell_(t) trajectory from the first code identifies the maximum Vol_cell_. The output parameter values of the first code at the maximum Vol_cell_ time point are then used as input parameter values for the second code, with the Vol_cell_ maximum value time point defining the start of the retrieval process. Assembling the two outputs gives the entire RVD trajectory.

### Tension-sensitive SAR + quanta-resident insidol permeability. Model iv, IT-CD_tsSAR+coiu_ (see **Figures 1,8**)

**Model iv**, or IT-CD_tsSAR+coiu_, allows for autonomous RVD due to a new feature, that each quantum has an insidol permeability P_insidol,*Qm*_ (µm/s). If flattened, the insidol flux per quantum is given by:

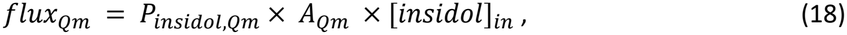

where *A_Qm_* is the area of a quantum. As just described, quantal flattenings and reinvaginations obey the **Model iii** rules. With **Model iv** (as for **Model ii**) down-shocks autonomously elicit both swelling (in this case, accompanied by quantal flattenings) then shrinkage (accompanied by quantal retrievals), yielding RVD. Note how this scenario differs from **Model iii**, where swell-induced flattening is elicited by a down-shock but an externally-imposed up-shock is required to elicit shrink-induced retrievals. The cellular events associated with quantal flattening (passive) and retrieval (which would be energy dependent) differ fundamentally from, say, the thermodynamically reversible activation and deactivation of a flux mechanism, as in **Model ii**, that can be modeled via a Boltzmann function. As indicated for **Model iii**, flattening and retrieval regimes are modeled as distinct processes.

## Results

Throughout, osmo-perturbation trajectory sets for the CD approach P-L/D models are presented in "excruciating detail" because the work is intended as a consultable resource and tool to facilitate CD approach modeling by others. SM-CD and CN-CD happen to represent particular cell types. IT-CD does not. Minutiae, sometimes provided as inset plots, demonstrate how CD approach tracking of parameters (covering time scales from milliseconds to many hours) yields exceptional precision for all elements of the simultaneous trajectory sets. The IT-CD details confirm that carefully constructed CD models remain computationally robust as diverse machinery is added (likewise for excitable models (Kalia et al., 2021; Morris et al., 2022). Here, added machinery serves to keep cell volume and membrane tension in check. Details show the machinery interacting with the "always-on" P-L/D process as it relentlessly sustains cellular ion homeostasis. Crucially, the detailed trajectories show how those interactions render the machinery’s osmo-mechanical feedbacks autonomous.

### The P-L/D feedback process is osmo-sensitive

In **Figure 2** four P-L/D models respond to up-shock, at t=50 s, then 550 s later, at t=600 s, down-shock back to normal, as labeled. The +32 mM up-shock reflects a clinical/experimental use of mannitol (Farlinger et al., 2013); “extose” signifies an external neutral osmolyte that (like sucrose or mannitol) is not a substrate for transporters. Trajectories are explained in the legend and the following paragraph, but first we summarize "the big picture" for this collection of trajectory sets. **Figure 2** illustrates P-L/D systems autonomously osmo-adjusting (see **Axiom 1**) via the in-built passive and active P-L/D mechanism feedbacks (“constraints”) set out in **Methods**. *Some key points*: **1)** {Vol_cell_}_adjusted_ is but one element of the multi-element osmo-adjusted P-L/D set-point, {[ionsX]_in_,Vol_cell_,V_m_}_adjusted_, **2)** with all else being equal, the permeability profile differences mildly affect the magnitude of adjusted set-point elements while strongly affecting osmo-adjustment dynamics, **3)** at up-shock, a small slowly decaying positive I_total_(t) yields a sustained V_m_ hyperpolarization, whereas at down-shock, a small slowly decaying negative I_total_(t) yields a sustained V_m_ depolarization, **4)** regardless of permeability profile, up-shock yields an elevated {[Na^+^]_in_}_adjusted_ and thus and elevated {ATP-consumption}_adjusted_, and vice versa for down-shock.

Since the focus of **Figure 2** is the impact of ion permeability profiles on P-L/D osmo-adjustment trajectories, an excessively large water permeability (*wfc*P_H2O_) is used. This is biophysically helpful; in conjunction with the instantaneous osmo-perturbations, it makes the initial ΔVol_cell_(t) step-like. Within milliseconds of up-shock to +32 mM extose, Vol_cell_ shrinks by ∼10% (blue step-like traces), then, for the next 550 seconds, Vol_cell_(t) in each model reflects its particular ion permeability profile (evident in the replotted Vol_cell_ trajectories, vertically-expanded and horizontally-compressed). The initial precipitous loss of cell water concentrates all cytoplasmic solutes; Δ[K^+^]_in_ is ∼+16 mM (and, not shown, likewise for Δ[An^-^]_in_) while Δ[Na^+^]_in_ is (depending on model) ∼+0.25 to +1.0 mM. Because pumping is steeply sensitive to [Na^+^]_in_ (see plot in Fig. 4A, Morris et al., 2022), the small abrupt ↑[Na^+^]_in_ transients yield small abrupt (model-specific) ↑ATP consumption transients. On-going Na^+^-extrusion then takes systems towards their {[Na^+^]_in_}_adjusted(+32mMextose)_ and thus {ATP consumption}_adjusted(+32mMextose)_ values. The **Figure 2** legend has itemized explanations for each osmo-adjustment trajectory feature, with further details and background in **Supplemental information**.

### Biologically realistic water permeability

For physiological contexts, the *wfc*P_H2O_ value of **Figure 2** is inappropriately large. **Figure 3** lowers it in SM-CD and CN-CD by 4 orders of magnitude (*wfc*P_H2O_=0.0002 µm^3^/s/Pa; osmo-perturbations remain instantaneous). Upon adding or removing 32 mM extose, **Figure 3Ai, Bi**, ΔVol_cell_ is now ∼50% complete in ∼10 s and ∼90% complete in ∼40 s, in line with data for small mammalian cells in microfluidics chambers (where solution changes are near-instantaneous). Chen et al., 2022 (their Fig. 4), for example, show lung cells shrinking in this time range while Hua and Pennell (2009), using strictly osmotic perturbations, show swelling of MDCK cells to be ∼90% complete in 60 s. The **Figure 3** *wfc*P_H2O_ value (0.0002 µm^3^/s/Pa) is used in all further computations (except as noted in **Figure 8**).

With the imposed Volcell changes now slowed (compare Volcell(t) in **Figure 3Ai** and **3Bi** with Volcell(t) in **Figures 2Ai** and **2Ci**), Δ[K^+^]in(t), Δ[Na^+^]in(t) and Δ[Cl^-^]in(t) all follow suit; see in **Figure 3** the Δ[ionX]in(t) insets. Thus, with ion flux pathways unchanged, a changed water permeability (due, say to aquaporin regulation as per Miermont et al., 2019; Netti et al., 2021 & 2025; Aggeli et al., 2021; Donaldson et al., 2023) could change Δ[ionsX]_in_ rates in osmo-perturbed cells. In **Figures 2** and **3**, SM-CD converges almost fully on the same osmo-adjusted steady-state during 550 s of up-shock; *wfc*P_H2O_ affects early shrink/swell dynamics, but not eventual osmo-adjusted P-L/D set-points. *In vivo* (e.g., Castro-Arnau et al., 2024), an adaptive *wfc*P_H2O_ value would be “workably slow", meaning it would allow time for cells that need to volume-regulate (not simply osmo-adjust) to activate the regulatory machinery that obviates the likelihood of rupture.

Both models depolarize with up-shock (V_m_(t), **Figure 3Ai, Bi**). Transient K^+^, Cl^-^ and Na^+^ currents (with their sum, I_total_) are elicited by the strictly osmotic perturbations (**Figure 3Aii, 3Bii**). **Figure 3Aiii, Biii** and then **Figure 3Avi, Biv** (note the time scale there) detail how the non-zero components of the I_total_ trajectories account for the V_m_(t) trajectories.

### Iso-osmotic cell volume regulation

Before addressing osmo-shock induced volume regulation (i.e., “aniso-osmotic” cell volume regulation) we note that “iso-osmotic cell volume regulation” also operates on the "platform" of a cell’s always-on P-L/D mechanism. For example, recent work shows that by up-regulating sodium-proton antiporters and chloride-bicarbonate exchangers, chemo-attractants cause migrating neutrophils to swell (Nagy et al., 2023; Adar 2025); net Na^+^ and Cl^-^ uptake plus osmotically-obliged water underlies this iso-osmotic "regulatory volume increase". We can use MN-CD and CN-CD (encountered in **Figure 2**) to illustrate how the P-L/D process underlies iso-osmotic volume regulation. Steady-state (set-point) values, {V_m_,[ionsX]_in,_Vol_cell_}, for MN-CD and CN-CD are listed in **Table 1** (evident too from the initial values in the **Figure 2C** and **D** trajectory sets). CN-CD has a Cl^-^-extruding KCl co-transporter (**Figure 2C** and **D**) and MN-CD does not; otherwise they are identical (including NAn^-^). [K^+^]_in_-driven Cl^-^ extrusion explains CN-CD’s slightly elevated {ATP consumption} (**Figure 2Ciii** vs **Diii**) and smaller {Vol_cell_} (**Figure 2, Ci** and **Di**), specifically, 2000 µm^3^ for CN-CD vs 2072 µm^3^ for MN-CD. Since {Vol_cell_}_CN-CD_<{Vol_cell_}_MN-CD_, any hormone that down-regulated CN-CD’s co-transporter would elicit *iso-osmotic swelling* (2000 µm^3^→2072 µm^3^). Inspection of steady-state (i.e., {V_m_, [ionsX]_in,_ Vol_cell_}) for CN-CD vs MN-CD (**Table 1**) shows that iso-osmotic "*volume* regulation", is, necessarily, the multi-faceted regulation of a system’s full P-L/D set-point. Similarly, if in say, SM-CD, a hormone "up-regulated" a NaKClCl co-transporter, SM-CD_NaKClCl_ would swell iso-osmotically to its regulated {Vol_cell_}, {V_m_} and {[ionsX]_in_} values. Upon subsequent down-regulation (back to plain SM-CD) *iso-osmotic shrinkage* would ensue as all system elements returned to the initial set-point, {V_m_,[ionsX]_in,_Vol_cell_}. For an example of a P-L/D system modeled with the co-transporter NaKClCl going from "off" to "on" then "off" again, see Fraser and Huang (2004; redrawn by Morris et al., 2022 in their Fig. 14E). Stangherlin (2023) points to co-transporter based iso-osmotic volume regulation as the principle means by which cells would achieve relative Vol_cell_ stability in the face of circadian variations in their soluble proteome (i.e., NAn^-^).

### IT-CD: a biophysical toy for studying osmo-regulation of P-L/D systems

In **Figures 2** and **3**, P-L/D system machinery is fixed, but in some cells, osmo-perturbations can recruit (“trigger, activate”) new cell machinery whose activities then integrate with the P-L/D system to mitigate possible negative consequences of osmo-shocks. To model such interactions heuristically, we devised IT-CD (see **Figure 1Bi**, **Table 1, Box 3**).

IT-CD is an inexcitable minimal P-L/D system (no co-transporters, hence {V_m_}_IT-CD_={E_Cl_}) whose resting permeability profile (P_Na_:P_K_:P_Cl_=0.08:1:0.125) resembles MN-CD, giving it a Pump-Leak dominated steady-state. Because IT-CD is spherical at steady-state (no excess plasma membrane surface area (SA)), it experiences bilayer strain with even the smallest ↑Vol_cell_. Its membrane capacitance (C_m_=4.84 pF) is appropriate for a spherical volume of 1000 µm^3^. IT-CD’s lack of “excess” membrane both shortens computations and facilitates interpretation of mechanics during perturbation trajectories. Models like SM-CD and CN-CD (see **Figure 1A**) with excess SA (unsupported by cortical cytoskeleton) would not "feel" small down-shocks. Mammalian cells typically have some excess SA adherent to a dynamic cortical cytoskeleton and can respond to osmotic perturbations by reversible unfolding of membrane (including caveolar membrane) plus detachment from the actin cortex (Norman et al., 2010; Sinha et al., 2011; Lavi et al., 2019; Roffay et al., 2021). IT-CD, in two of its guises, is supplied with a reversibly recruitable membrane reserve (**Figure 1Biii, iv**), but no cortical cytoskeleton.

The normal external milieu for IT-CD (**Table 1**) is 330 mOsm (like the 310 mOsm milieu of **Figures 2** and **3**, but with 40 mM extose added and 10 mM NaCl removed). IT-CD contains “insidol”, a neutral osmolyte, present at vanishingly small (zero) levels in the external milieu. For reference, myo-inositol, sorbitol, betaine, taurine and proline are examples of neutral cytoplasmic osmolytes (Pasantes-Morales et al., 2006: Lang, 2007; Netti et al., 2018; Su et al., 2022).

Insidol requires a transporter to exit the cell. Two distinct insidol uniporter species are imagined here, one for each of two differently-configured IT-CD variants. These notional uniporters are functionally simpler than the assorted co-transporters used by the above-listed cytoplasmic osmolytes. One (**Figure 1Bii**) is a tension-sensitive insidol uniporter (tsiu), present uniformly in the plasma membrane and inactive unless membrane tension exceeds zero. The other (**Figure 1Biv**), a constitutively operative insidol uniporter (coiu) is not tension-sensitive and is located exclusively in membrane trafficking quanta. In unperturbed IT-CD, the reservoir of trafficking quanta is attached at the inner face of the plasma membrane as closed lumenless invaginations. Near-lytic membrane tension causes a quantum to flatten, letting its coius support insidol efflux. In a sufficiently shrunken IT-CD, an unspecified mechanism (it would be energy-dependent) retrieves (re-invaginates) a quantum. The tension-sensitive trafficking scenario envisaged echoes that for caveolae (Sinha et al., 2011).

Having situated IT-CD in a 330 mOsm normal external medium, assigned a permeability profile, a C_m_ and an initial insidol quantity (Nnosm, see **Methods**), an NAn^-^ value (quantity of cytoplasmic monovalent anionic Donnan effectors) was chosen that makes {Vol_cell_}_IT-CD_ converge on 1000 µm^3^ (see **Table 1**). For reference, a spherical volume of 1000.0 µm^3^ has radius of 6.204 µm and a surface area (SA) of 483.6 µm^2^.

Throughout, to allude to the membrane surface area (=SA_0_ at initially) in perturbed cells, we use the term Operational Area (OA, given in µm^2^) to recognize that membrane strain and/or membrane trafficking events will affect the actual area. Another term used is Perfect Sphere Area (PSA, given in µm^2^). In swelling and shrinking cells, PSA(t) signifies the SA of a sphere of volume, Vol_cell_(t), whether the cell is spherical (and possibly swollen) or non-spherical (as when an initially spherical cell shrinks, in which case OA>PSA). In a spherical cell OA=PSA. When OA>PSA, the excess, OA–PSA, indicates the extent of membrane floppiness. Floppy membrane is subject to the thermal fluctuations that, via (unspecified) membrane trafficking machinery, make it available for retrieval in two of the IT-CD variants (**Figure 1Biii, iv**). The resting state sphericity of IT-CD facilitates our use, here, of Vol_cell_ as a proxy for monitoring near-lytic membrane tension. Given a tensile strain limit of 1.04 (i.e., at 4% areal expansion) IT-CD would rupture at Vol_cell_=1061 µm^3^.

Instantaneous osmo-perturbations (though difficult to approach experimentally) are used to help clarify how osmo-response time courses depend on various cell traits. Because no osmo-regulatory machinery could act instantaneously, swelling must not outpace regulatory actions, mandating an appropriately small *wfc*P_H2O_ (as per **Figure 3**).

### Model i, IT-CD_plain_: osmo-adjustment and rupture

In **Figure 4A**, IT-CD_plain_ (**Model i** of **Figure 1B**) adjusts to a range of up- and down-shocks (+ and – extose) imposed at t=50 s; at t=950 s, convergence on {Vol_cell_}_adjusted_ is nearly complete. Approximate shrink and swell half-times (i.e., ((Vol_cell_(950 s)–Vol_cell_(0 s))/2)) are in the ∼4-5 s range: 4.2 s and 4.8 s, for +32 mM and +16 mM extose and 4.8 s, 5.0 s, 5.2 for -5 mM, -10 mM and -15 mM extose. Swelling IT-CD_plain_ in −20, −25 and −30 mM extose causes rupture at 17.6, 8.8 and 6.2 s (i.e., when Vol_cell_ reaches 1061 µm^3^, taking OA to the 4% areal strain limit). With slower solution changes (i.e., non-instantaneous, as in experimental situations) and/or even smaller *wfc*P_H2O_ values, larger-valued half-times and times-to-rupture result (not shown).

In **Figure 4B,C** IT-CD_plain_ is reversibly up-shocked (+32 mM extose, as for **Figures 2** and **3**) and reversibly down-shocked to a non-rupturing value (-15 mM extose). As expected given their similar permeability profiles, the +32 mM extose P-L/D osmo-adjustment trajectories of IT-CD and MN-CD (**Figures 4B** and **2D**) closely resemble each other. The IT-CD osmo-adjustment trajectories in -15 mM extose (**Figure 4C**) are essentially smaller mirror images of those for +32 mM extose (**Figure 4B**).

### Sensing intensive cell properties to regulate extensive cell properties

Cells cannot sense (measure) their extensive properties (e.g., Vol_cell_ and SA; see Morris and Homman, 2001; Morris, 2002) but they can and do react quantitatively to intensive property changes that vary reliably with ΔVol_cell_ or with ΔSA. Thus, when, due to a osmo-induced ΔVol_cell_, [Na^+^]_in_ rises/falls, it causes the 3Na^+^/2K^+^-ATPase (pump) rate to rise/fall (see ATP-consumption in **Figures 2,3, 4**; pump-rate as a function of [Na^+^]_in_ is plotted in Fig. 4A of Morris et al., (2022)). Watanabe et al., (2021) conclude that physicochemical phase separations could contribute to osmo-sensing (based on findings that macromolecular crowding associated with hyperosmotic stress, hence with ↓Vol_cell_, induces condensates of specific regulatory proteins) though such signalling would be protracted. Another possibility: if cyto-dilution accompanying ↑Vol_cell_ modified intrinsically disordered regions of certain kinases (Boyd-Shiwarski et al., 2022), it might change their activity (i.e., rate) in diverse ways that fed back on (i.e., regulated) Vol_cell_. Similarly, “osmo-sensitive” activity (open probability, hence flux rates) of some "volume"-regulated ion channels might change because disordered cytoplasmic regions respond to reduced ionic-strength (discussed by Strange et al., 2019). The open probability of "volume"-regulated Piezo channels, on the other hand, varies directly with membrane tension (Xiao 2024; Michelucci and Catacuzzeno 2024), thus, with SA strain and (in a spherical cell) with Vol_cell_. In the next section, a "toy uniporter" is envisaged as a solute transporter sensitive to membrane tension (an intensive property), such that (for modeling purposes) Vol_cell_ of a spherical cell can serve as proxy for strain/tension.

### Model ii, IT-CD_tsiu_: autonomous RVD

Furnishing the IT-CD plasma membrane with **t**ension-**s**ensitive **i**nsidol **u**niporters (tsiu) yields IT-CD_tsiu_ (**Model ii**, **Figure 1Bii**). The membrane experiences zero membrane strain when Vol_cell_≤1000 µm^3^, so at rest, the activation probability for the tsius (Prob_active_) is zero (see **Eq. 16b**). As per **Eq. 16a,b** and **Figure 5xii**, for Vol_cell_>1000 µm^3^, the tension-sensitive activation of tsius follows a sigmoid with an assigned steepness B and a mid-point corresponding to the tension experienced at 2% areal strain. We note that real cells would be kept safer with a steeper sigmoid activation curve and a midpoint smaller than 2% strain. IT-CD_tsiu_’s maximal permeability to insidol (P_insidol*MAX*_, in units of µm^3^/s) is achieved when its tsiu population is at Prob_active_=1. Because no restorative mechanism for insidol is modeled, it is imperative that Prob_active_=0 in unperturbed IT-CD_tsiu_. Upon instantaneous down-shock, Vol_cell_ and Operational Area (OA) both increase smoothly (**Figure 5i, ii**), but Prob_active_ does not (**Figure 5iii, inset**); consistent with **Eqs 16a,b,** Prob_active_ steps 0 to a value (∼0.12) whose magnitude reflects the steepness and midpoint of the tsiu "activation sigmoid" (**Figure 5xii**).

**Figure 5.**
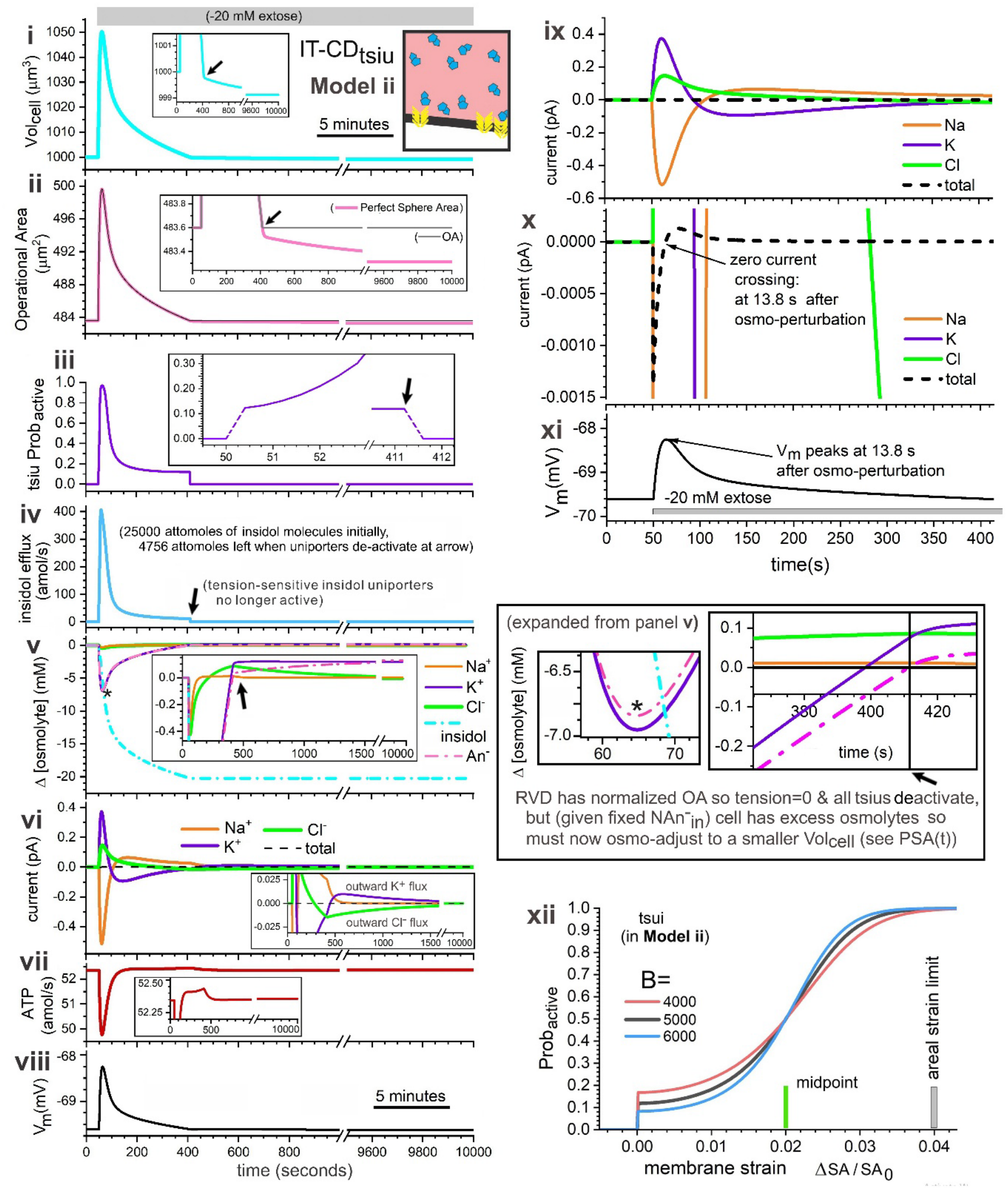
Model ii, IT-CD_tsiu_ (=IT-CD_plain_+tension-sensitive insidol uniporters) exhibits RVD. IT-CD_tsiu_ with P_insidolMAX_=20 μm^3^/s. At t=50 s, down-shock to −20 mM extose. (**i**) In −20 mM extose, Vol_cell_ increases then decreases. Inset: arrow highlights t=411.2 s and shows {Vol_cell_}_regulated(-20extose)_<{Vol_cell(initial)_} at t=10000 s. (**ii**) Operational Area (OA) and Perfect Sphere Area (PSA) coincide until arrow (inset), after which PSA<OA (membrane becomes slightly floppy). Throughout, PSA(t) changes in synch with Vol_cell_(t) (compare insets to **i** and **ii**). (**iii**) Prob_active_ for tsius falls to 0 (all tsius deactivate) at the arrow (t=411.2 s; see also in **i-v**). Consistent with **Eq. 16a,b** (and the 0.02 s computational time-step) the inset (note interrupted x-axis) shows that Prob_active_ jumps 0 to ∼0.1 when strain commences, ∼0.12 to 0 when strain ends. (**iv**) Insidol efflux increases, decreases, then abruptly stops. Starting from 25000 amol, the insidol quantity drops to 4756 amol (arrow). (**v**) During RVD, [insidol]_in_ only decreases, whereas permeant [ionX]_in_s first decrease then increase due to the ongoing P-L/D process. At the arrow, RVD *per se* is accomplished but steady-state is not yet attained. Δ[An^-^]_in_(t), i.e., the [Donnan effectors]_in_ trajectory plotted is hard to discern so the regions indicated via the asterisk (*) and arrow (at t=411.2 s) are redrawn, expanded (box, at right). The (*) highlights the spontaneous onset of RVD as Vol_cell_ peaks, then, due to insidol and H_2_O loss starts to fall; [An^-^]_in_ starts increasing, while [insidol]_in_ continues to fall. The other expanded area (arrow) shows that after insidol efflux ceases, every [ionX]_in_ keeps changing till steady-state is reached. (**vi**) Current trajectories show the pattern of fluxes during RVD *per se* and (see inset) during osmo-adjustment to steady-state where (with Vol_cell_ slightly smaller than initially) [An^-^]_in_ is slightly larger (**v** inset). The expanded **v** region (bottom right) focuses around t=411.2 s (i.e., RVD *per se* achieved, all tsius deactivated). At this point Δ[An-]_in_=0; in spite of the hypo-osmotic milieu, [An-]_in_ is "back to normal", but "excess" insidol loss puts [Sol]_in_<[Sol]_ext_ so autonomous osmo-adjustment to steady-state ensues. (**vii**) ATP-consumption, as always, tracks [Na^+^]_in_. (**viii**) V_m_(t) and I_total_(t) across the membrane that causes it are addressed along with (**ix,x,xi**), which focus on the RVD *per se* portion of **vi** and **viii** (i.e. till t=411.2). For convenience, 5 minute scale bars (**i,vii**) are provided in addition to the time scale in seconds. (**xii**) The Prob_active_(strain) function for tsuis (from **Eqs 16A,B**) as explained in **Methods**.

We saw that IT-CD_plain_ exposed to **-**20 mm extose ruptures at 1061 µm^3^ after swelling for 17.6 s (**Figure 4**). But IT-CD_tsiu_, having swollen to 1050 µm^3^ after ∼14 s, spontaneously begins shrinking (**Figure 5i, ii**) because, due to the ongoing insidol loss (via strain-activated tsius, **Figure 5iii, iv,v**), osmotically-obliged loss of water now prevails. Autonomously at this point, IT-CD_tsiu_ is undergoing regulatory volume decrease (RVD). The **Figure 5** trajectory set details a two-stage convergence on the regulated steady-state in −20 mM extose. For the first stage, swelling-recruited RVD machinery (the tsius) are active. Then at t=411.2 s, all strain is relieved. Insidol loss to this point has left the cytoplasm very mildly hypo-osmotic relative to the external (-20 mM extose) milieu. The second stage is the time post t=411.2 s. Via P-L/D adjustment (all cellular machinery now unchanging), IT-CD_tsiu_ in −20 mM extose converges slowly to its fully regulated steady-state (**Axiom 2**). As **Table 2** lists, that state differs sharply with respect to {[insidol]_in_} with all other values are almost the same as originally in the normal milieu.

**Table 2.** IT-CD_tsiu_ RVD in −20 mM extose

| **P-L/D set-point element** | ***Initial value***<br>(milieu: 330 mOsm) | ***Regulated value***<br>(milieu: 310 mOsm) |
|---|---|---|
| **{Vol<sub>cell</sub>}** | 1000 µm<sup>3</sup> | 999.12 µm<sup>3</sup> |
| **{V<sub>m</sub>}** | -69.6 mV | -69.6 mV |
| **{[insidol]<sub>in</sub>}** | **25 mM** | **4.76 mM** |
| **{[K<sup>+</sup>]<sub>in</sub>}** | 144.6 mM | 144.8 mM |
| **{[Na<sup>+</sup>]<sub>in</sub>}** | 7.85 mM | 7.85 mM |
| **{[Cl<sup>-</sup>]<sub>in</sub>}** | 9.23 mM | 9.22 mM |
| **{[An<sup>-</sup>]<sub>in</sub>}** | 143.3 mM | 143.4 mM |

This RVD process is expedited by various modeling simplifications, starting with cell sphericity and use of a neutral rather than ionic regulatory osmolyte. Even so, the process has many "moving parts”, which we itemize next. Because swelling immediately strains the membrane, activating tsius, Prob_active_>0 at the first-plotted post-shock time-point (**Figure 5iii inset**) then increases (for ∼14 s) as swelling continues.

As IT-CD_tsiu_ swells it “dumps" osmolyte (**Figure 5iv**), slowing swelling but also mitigating the extent of membrane strain. As Prob_active_ approaches unity (**Figure 5iii**), shrinkage autonomously commences (**Figure 5i**). RVD *per se* is underway because H_2_O loss (accompanying insidol efflux) has outpaced the H_2_O uptake elicited by the −20 mM extose perturbation. Cytoplasmic osmo-dilution during the initial swelling reduces [K^+^]_in_, [Na^+^]_in_, [Cl^-^]_in_, [An^-^]_in_ and [insidol]_in,_ as seen in **Figure 5v**. That plot also shows that it is only for [insidol]_in_ that the decreased concentrations are irreversible. Because the cellular Donnan effector quantity, NAn^-^, is fixed, [An^-^]_in_(t) simply tracks Vol_cell_(t). The fixed Donnan effector quantity makes unobtrusive NAn^-^ the most consequential determinant of {Vol_cell_} for the regulated P-L/D system. As for the Pump and Leak of "P-L/D", they appear in **Figure 5vi** as transient currents through P_K_, P_Na_, P_Cl_ and the Na/K pump (with I_pump_ proportional to the [Na^+^]_in_-dependent ΔATP consumption (**Figure 5vii**)). In systems with co-transporters (like CN-CD in **Figure 2**), their fluxes would be included there too. Here the RVD process in −20 mM extose is modeled for a cell initially at {Vol_cell_}=1000 µm^3^, with {[insidol]_in_} =25 mM (hence, an initial 25000 amol insidol). If (by computational fiat) exposure of IT-CD_tsiu_ to −20 mM extose was accompanied by simultaneous removal of 20000 amol of insidol, {Vol_cell_}_regulated-20mMextose_ would also be precisely 1000 µm^3^. However, insidol loss IT-CD_tsiu_ occurs via an efflux path whose Prob_active_ remains >0 until the membrane strain falls to 0, with a unidirectional flux rate for insidol proportional to [insidol]_in_(t), Prob_active_(t), the chosen P_insidol*MAX*_ =20 μm^3^/s and *wfc*P_H2O_=2x10^-4^µm^3^/(sPa) (see **Eq. 17**). As **Figure 5i -iv** shows, at the point when zero-strain elicits Prob_active_=0 (whereupon efflux stops), insidol loss has slightly exceeded 20000 amol (4756 amol, not 5000 amol, remains) so Vol_cell_, is slightly <1000 µm^3^. Autonomously, in the hypo-osmotic milieu, IT-CD_tsiu_ (its NAn^-^ unchanged) has regulated to a near-normal Vol_cell_ and has "turned off" its regulatory machinery, but this has left [Sol]_in_ slightly <[Sol]_ext_. This elicits autonomous P-L/D osmo-adjustment. Osmo-adjustment is evident (post-t=411.2 s; arrow) in the Δ[Cl^-^]_in_ and Δ[An-]_in_ trajectories, for instance, of **Figure 5v**. The concurrent charge-balancing and osmo-balancing slowly brings the system to its fully regulated steady-state where [Sol]_in_=[Sol]_ext_ (**Eq. 10**) (see **Table 2** set-point values), at which {Vol_cell_}_regulated_ is slightly less than {Vol_cell_}_initial_ (as per inset, **Figure 5i**).

IT-CD_tsiu_ steady-state ATP-consumption is 52.4 amol/s (**Figure 5vii**). Upon down-shock, it transiently decreases, picking up again as shrinkage begins, then overshooting slightly when ongoing flux adjustments elevate [Na^+^]_in_ to a level that stimulates above-normal pumping (see inset). After "RVD proper" ends (t=411.2), minor ATP-consumption variations reflect the pump’s fine-tuning contributions as IT-CD_tsiu_ converges on its regulated set-point. For this particular RVD process (designed to have no altered ion permeabilties), the pump’s principal role is "house-keeping" but this is non-trivial. A down-shocked cell can only exploit an energetically down-hill neutral osmolyte efflux to autonomously regulate its set-point because the regulatory process plays out in a fully-fueled, always-on, P-L/D platform.

For some cells, RVD voltage excursions (e.g., Müller cells (Fernández et al., 2013)) are associated with "volume-regulatory" recruitment of ion channels (Fernández-Fernández et al., 2002). It is thus worth highlighting the following: the strictly osmotic down-shock depolarizes then repolarizes IT-CD_tsiu_ (**Figure 5viii**) even though the absolute and relative values of P_K_, P_Na_ and P_Cl_ (along with [K^+^]_ext_ and [Na^+^]_ext_ and [Cl^-^]_ext_) are all fixed. Swelling recruits no new ion flux pathway. In **Figure 5vi** the magnitude of each I_X_(t) depends on the relevant P_X_ value, the relevant electro-diffusive driving force, the I_pump_ contribution (for I_Na_ and I_K_) and the ever-operative P-L/D constraints. Summed, they give I_total_. Close inspection (**Figure 5ix, x**) reveals that I_total_(t) begins with a non-zero transient. This is what discharges/re-charges C_m_, thereby accounting for the RVD-related voltage transient (**Figure 5xi**). While the physics is that the net charge time course (time-integral of net current) shapes the V_m_ excursion, it is easier to see how the time derivative of V_m_(t) corresponds to I_total_(t); arrows in **Figures 5x, xi** point out that V_m_(t) peaks precisely when I_total_(t) crosses 0 pA.

P_insidol*MAX*_ (plasma membrane permeability to insidol with all tsius activated (i.e., Prob_active_=1)) is the key RVD-related parameter for IT-CD_tsiu_. Physiologically, P_insidol*MAX*_ values could vary because tsiu membrane density changed or because molecular modification of extant tsius changed their insidol turnover rate. In **Figure 5**, using P_insidol*MAX*_=20 µm^3^/s, RVD in −20 mM extose succeeds. However, with P_insidol*MAX*_ 10-fold smaller (2 µm^3^/s) rupture occurs at 21.9 s (not shown), which is only a few seconds later than for IT-CD_plain_ (17.6 s, **Figure 4A**). On the other hand, P_insidol*MAX*_=2 µm^3^/s can support RVD if, as in biological settings, osmo-perturbation rates are non-instantaneous. Exposed gradually to −20 mM extose (a 60 second linear ramp, not shown), IT-CD_tsiu_ with P_insidol*MAX*_=2 µm^3^/s accomplishes RVD; in this case shrinkage starts as soon as the down-shock ramp stops, after which RVD *per se* is complete at ∼7 minutes (with peak Vol_cell_ ∼1038 µm^3^, peak Prob_active_ ∼0.75, and peak strain ∼2.5% all attained at t=60 s).

**Figure 6** continues with IT-CD_tsiu_ and P_insidol*MAX*_ =2 µm^3^/s. Using a two-instantaneous-steps osmo-perturbation to −20 mM extose, it further illustrates that for this regulatory process, “sufficient insidol permeability" and "osmo-perturbation rate" need to be addressed together. **Figure 6A** shows this IT-CD_tsiu_ system (which, as just indicated, would have ruptured by 22 s when instantaneously exposed to −20 mM extose) responding to instantaneous -15 mM extose with RVD. When that RVD is interrupted by a further (instantaneous) -5 mM extose drop (the milieu is now −20 mM extose) a smaller RVD ensues. For this particular two-step perturbation to −20 mM extose, the full RVD trajectory is far longer (62 minutes; **Figure 6C**) than for the 60 s linear ramp (P_insidol*MAX*_ =2 µm^3^/s) and for the instantaneous −20 mM extose with P_insidol*MAX*_=20 µm^3^/s (10-fold higher; **Figure 5i**). For those two, RVD *per se* takes ∼7 and ∼6 minutes respectively. Critically, all these systems eventually converge on almost identical −20 mM extose regulated set-points. The minor differences arise because, as explained above, a smaller P_insidol*MAX*_, enables fuller insidol retention at the point that RVD *per se* ends (Prob_active_=0), after which (shrink-inducing) osmo-adjustment finalizes convergence on the regulated steady-state.

**Figure 6.**
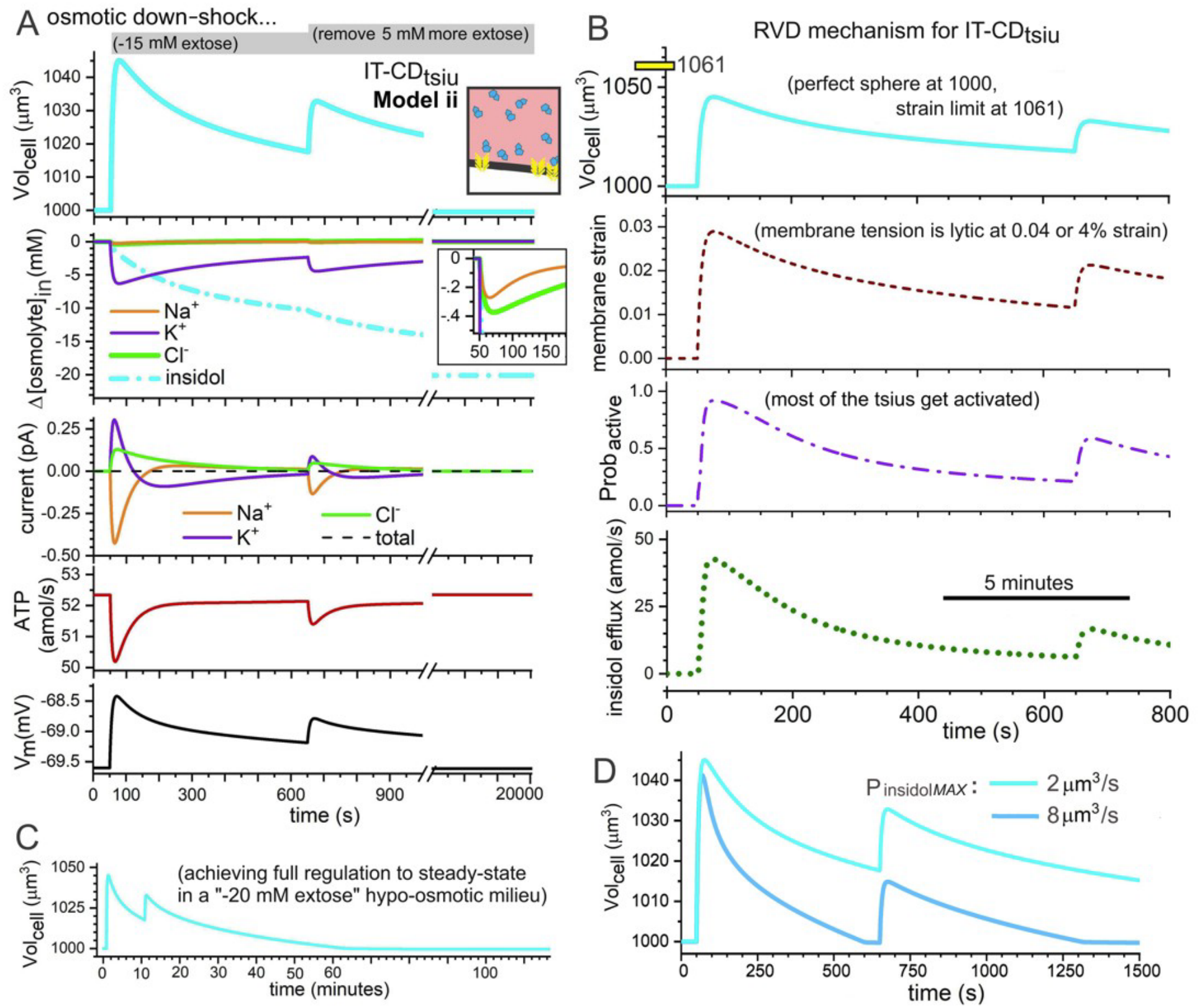
RVD in IT-CD_tsiu_ (Model ii) down-shocked stepwise to −20 mM extose. For (**A,B,C**) P_insidol*MAX*_ = 2 µm^3^/s. Note that in **C**, the time scale is in minutes. (**D**), as explained in the text, compares Vol_cell_ trajectories for P_insidol*MAX*_ = 2 and 8 µm^3^/s.

**Figure 7.**
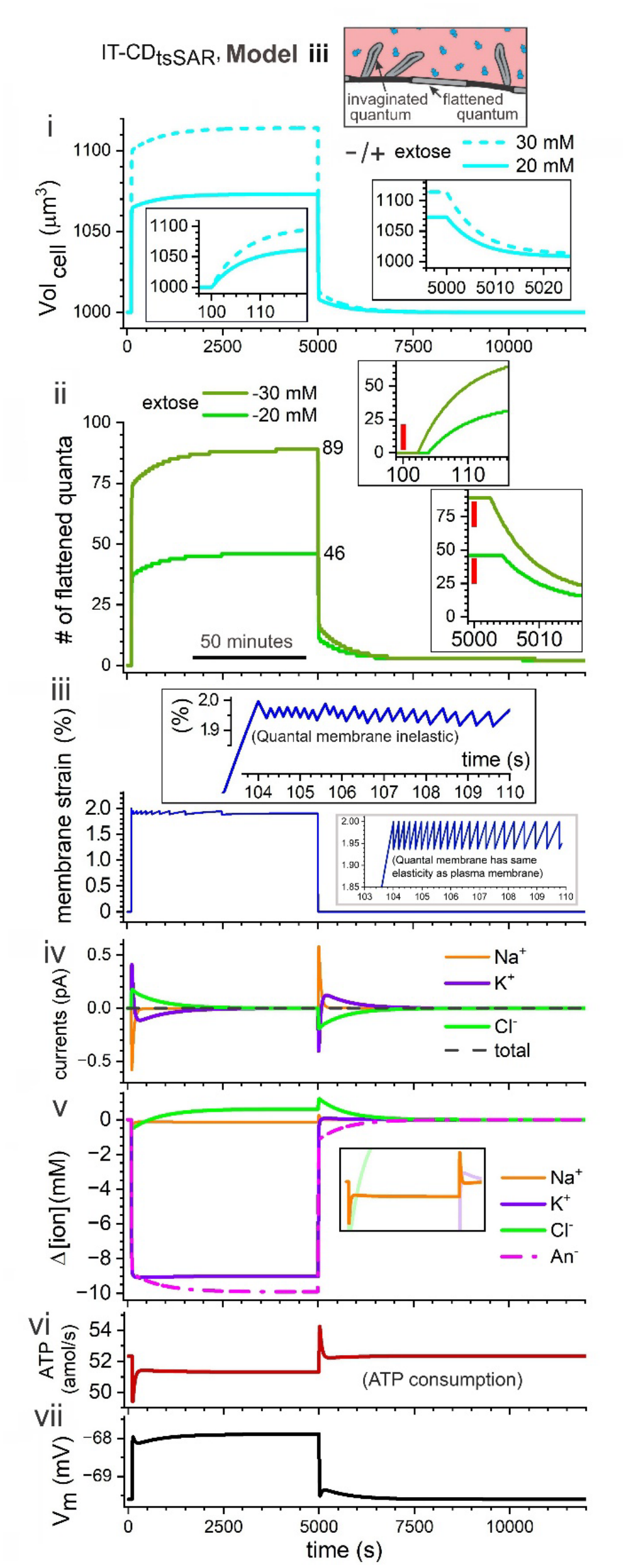
Membrane tension buffering by IT-CD_tsSAR_ (Model iii) lets it survive down-shocks that rupture IT-CD_plain_. Down-shock occurs at 100 s, and up-shock (back to normal) at 5000 s. Panels **i,ii,iii,** address the tension-sensitive SAR process that, by flattening of membrane quanta, enables safe swelling beyond the normal rupture volume (1061 µm^3^); later, up-shock elicits retrieval of quanta. Insets in show that while swelling and shrinking (**i**) begin immediately (t=100 s and 5000 s respectively) there is a delay of several seconds for both flattening and retrieval (insets with red markers in **ii**) till membrane trafficking criteria are met. Panels **iii-vii** refer only to -/+20 mM extose. (**iii**) Membrane strain rises precipitously (0% to 2%) during the 4 s after downshock (see inset) then almost "flatlines" (the sawtooth is explained in the text). This is membrane tension homeostasis. With flattening and later retrieval proceeding autonomously, panels **i,iv-vii** pertain to the always-on osmo-adjusting P-L/D process. The vertically expanded Δ[Na^+^]_in_ inset (panel **v**) confirms that a small reversible ↓[Na^+^]_in_ accounts for the ATP consumption trajectory. Because no capacitance is ascribed to the quanta, in (**vii**) V_m_(t) is the result of an invariant 4.84 pF being discharged/recharged as IT-CD_tsSAR_ osmo-adjusts in response to the -/+ 20 mM extose perturbation. All X axes are in seconds, but for convenience, panel **ii** has a 50 minute bar.

**Figure 8.**
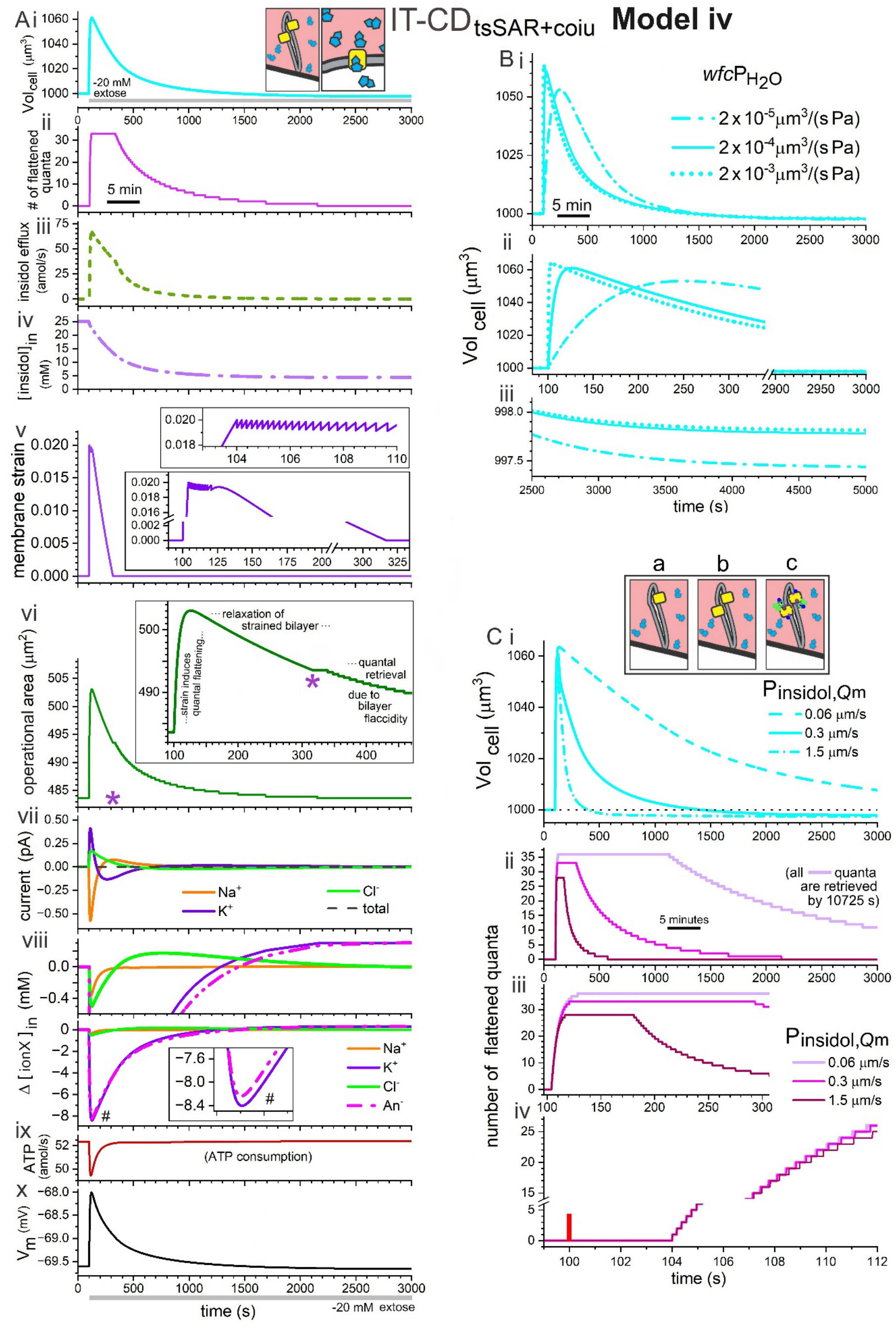
Exploiting tension sensitive membrane trafficking to accomplish autonomous RVD; IT-CDtsSAR+coiu, (Model iv). Down-shock (-20 mM extose) at t=100 s. Qtotal=100 and area per quantum (A*Qm*)=0.3µm^2^. For **A** and **B**, Pinsidol,*Qm*=0.3µm/s. For **A** and **C**, *wfc*PH2O=2x10^-4^µm^3^/(sPa). All *X*-axes are in seconds, but several 5 minute bars are provided. (**A**) Trajectories **i** and **vii-x** pertain to the ongoing P-L/D process and trajectories **ii-vi** show the swell-recruited volume regulatory machinery autonomously interacting with the P-L/D process. Part of **Aviii** is plotted twice (note *Y*-axis scales). (**Bi,ii,iii**) Volcell(t) during RVD with *wfc*PH2O values as labeled and Pinsidol,*Qm* 0.3µm/s (note different time scale on bottom plot). Retained insidol quantity for smallest to largest *wfc*PH2O: 4293.0 amol, 4387.9 amol, 4396.8 amol). (**Ci**) Volcell(t) during RVD for Pinsidol,*Qm* values as labeled and *wfc*PH2O=2x10^-4^µm^3^/(sPa). The "**a**,**b**,**c"** cartoon signifies that Pinsidol,*Qm* could vary because coiu membrane density varied (as per **a** vs **b**), or coiu-modulation (as per **b** vs **c**) could change insidol turnover rates. (**Cii-iv** ) details, on 3 time frames, of the quanta-flattening trajectories pertaining to **Ci**. Note that each step in the Pinsidol,*Qm*=0.3µm/s version of the **Civ** flattening "staircase" corresponds to one "strain spike" in the top inset of **Av.**

**Figure 6A** includes the underlying P-L/D process trajectories plus the regulated tsui-dependent loss of [insidol]_in_ needed for RVD. **Figure 6B** quantifies how insidol loss is controlled by showing the straightforward relationships between Vol_cell_, membrane strain, Prob_active_ for tsius, and the attendant rate of insidol loss (thence the osmotically-obliged H_2_O loss indicated by Vol_cell_(t)). As Vol_cell_ increases, membrane strain approaches, without reaching, the lytic value. This reflects the modeled choices for the sigmoid tsiu activation curve’s strain range (determined by the midpoint) and its steepness (**Figure 5xii**) plus the P_insidol*MAX*_ value. After ∼27 s of swelling, with Vol_cell_=1045 µm^3^, tsius’ Prob_active_ reaches ∼0.92. There, the steadily-increasing insidol efflux has reduced [insidol]_in_ enough so that osmotically-obliged H_2_O-*loss* dominates; spontaneous shrinkage begins (with insidol efflux continuing). As shrinkage slackens the strain, the insidol efflux rate slows. At the down-shock from -15 mM to −20 mM extose, a smaller version of this scenario develops, with Prob_active_ peaking at 0.59.

**Figure 6A** includes the underlying P-L/D process trajectories plus the regulated tsui-dependent loss of [insidol]_in_ needed for RVD. **Figure 6B** quantifies how insidol loss is controlled by showing the straightforward relationships between Vol_cell_, membrane strain, Prob_active_ for tsius, and the attendant rate of insidol loss (thence the osmotically-obliged H_2_O loss indicated by Vol_cell_(t)). As Vol_cell_ increases, membrane strain approaches, without reaching, the lytic value. This reflects the modeled choices for the sigmoid tsiu activation curve’s strain range (determined by the midpoint) and its steepness (**Figure 5xii**) plus the P_insidol*MAX*_ value. After ∼27 s of swelling, with Vol_cell_=1045 µm^3^, tsius’ Prob_active_ reaches ∼0.92. There, the steadily-increasing insidol efflux has reduced [insidol]_in_ enough so that osmotically-obliged H_2_O-*loss* dominates; spontaneous shrinkage begins (with insidol efflux continuing). As shrinkage slackens the strain, the insidol efflux rate slows. At the down-shock from -15 mM to −20 mM extose, a smaller version of this scenario develops, with Prob_active_ peaking at 0.59.

**Figure 6D** shows that RVD speed increases with increased P_insidol*MAX*_. Here, Vol_cell_(t) from the 2-stage down-shock of **Figure 6ABC** is compared to that with P_insidol*MAX*_ 4X higher, at 8 µm^3^/s. For both, H_2_O influx dominates for ∼10-12 s. The 8 µm^3^/s version (swollen to 1041 µm^3^ after ∼20 s) begins shrinking first and its step-one RVD finishes sooner (namely at ∼t=550 s, when all tsius deactivate). It is clear, ∼50 s later at the step to −20 mM extose, that more than enough insidol was retained to accomplish a second RVD (-15 mM to −20 mM extose). The complete two-step RVD with P_insidol*MAX*_=8 µm^3^/s takes ∼20 minutes, with 4779 amol insidol retained, while the P_insidol*MAX*_=2 µm^3^/s case takes ∼60 min (**Figure 5C**), with 4878 amol insidol retained.

For all the successful RVDs (different perturbations, different P_insidol*MAX*_ values), the sigmoid tsiu tension-sensitivity was as per **Figure 5xii**. It was robustly appropriate for those cases, in that, without saturating the Prob_active_, most of the tsui population was recruited. As explained at the outset we did not maximize IT-CD_tsiu_’s tension-sensitivity. The modeled responses in the toy system, IT-CD_tsiu_, suggest that actual cells would have considerable latitude in "parameterizing" their volume regulatory machinery. They illustrate a simple but consequential concept: for successful (adaptive) volume regulation, the physiologically-acceptable "parameter space" will be wider where slower recruitment of regulatory machinery and/or a lengthy RVD time courses are adequate, and narrower where high-speed RVDs are required.

### Model iii, IT-CD_tsSAR_: membrane tension homeostasis (“tension buffering”) via membrane trafficking

Plasma membranes are structurally complex. Thus, while "increased and decreased membrane tension in intact cells" is easy to allude to, it is hard to measure or even hard to accurately define. Nevertheless, multiple experimental approaches have found that various exocytotic processes (involving caveolae and other membrane reservoirs) and endocytic processes (including pinocytosis) are sensitive to membrane tension in ways that allow them to contribute to control of cell surface area (SA) and membrane tension. Exocytosis accelerates with elevated membrane tension while endocytosis (and pinocytosis) rates decrease and increase respectively as membrane tension increases and decreases (Dulhunty and Franzini-Armstrong, 1975; Dai et al., 1995; Dai and Sheetz, 1995; Morris and Homann, 2002; Sens and Turner, 2006; Sinha et al., 2011; Gauthier et al., 2011,2012; Pietuch et al., 2013; Shi and Tobias, 2015; Ferguson et al., 2017; Wang and Galli, 2018; Morris, 2018; Riggi et al., 2019; Mao et al., 2021; Deisl et al., 2021; Djakbarova et al., 2021; Kaplan et al., 2022; Gomis Perez et al., 2022; Lolo et al., 2023; Raj et al., 2024).

Membrane tension-homeostasis, also called tension buffering, guards against strain-induced membrane rupture and against excessively "floppy" membranes. Vesicle shedding (van Niel et al., 2018) is one example of cytomorphic degradation linked to floppy membranes. Both strain and floppiness can be osmotically-induced. We can therefore address membrane tension homeostasis via a P-L/D model equipped for tension-sensitive membrane-trafficking. That model’s swell/shrink-recruited machinery we designate a "tension-sensitive surface area regulator" (tsSAR). The P-L/D model in this case is IT-CD_tsSAR,_ as cartooned in **Figure 1Biii**, Model **iii**. Note that (unlike in **Model ii** or in **Model iv**) insidol has no role here.

Formally, plasma membrane tension and floppiness are the relevant intensive properties for IT-CD_tsSAR_ and it is their magnitudes that affect rates of trafficking events that regulate the extensive cell property, cell surface area (SA). Since neither membrane tension nor floppiness (a membrane’s tendency to fluctuate) are readily measurable in living cells (see Boal, 2012; Boyd and Kamat, 2018; Lipowsky, 2018; Mandal et al., 2024) we adopt ultra simple metrics and a spherical model cell. In IT-CD_tsSAR_ near-lytic membrane tension (2% strain) deterministically triggers "exocytosis", while excess membrane floppiness equivalent to the area of three quanta deterministically triggers "endocytosis". Vol_cell_ serves as proxy for quantifying both traits in connection with Perfect Sphere Area (PSA). As seen in the previous model (beyond the arrow in **Figure 5ii**), when PSA<OA, a membrane is floppy. For IT-CD_tsSAR_, the extent of floppiness is continually tracked as the value OA(t)-PSA(t). Strain-induced areal expansion increases OA (as was seen in **Figure 5ii**, from initial swelling till the arrow) and for IT-CD_tsSAR_, so too does exocytotic addition of surface area. As detailed in **Methods** IT-CD_tsSAR_ engages in trafficking if its membrane is either dangerously tense (strain reaches a specified value) or “excessively floppy" (OA-PSA exceeds a specified area).

Cartoons (**Figure 1Biii** and the top of **Figure 7**) depict the key feature of IT-CD_tsSAR_, namely tension-sensitive membrane trafficking quanta whose flattening and retrieval represent exocytosis and endocytosis respectively. In cells, such events are complex and diverse (e.g., Loh et al., 2019) but we do not model specific cell biological or membrane mechanical features. What is novel and central here is to have mechanosensitive membrane trafficking embedded in a P-L/D system, and responsive to the membrane-strain or membrane-relaxation associated with osmo-perturbations (down-shocks or up-shocks respectively). Given the perturbations, trafficking proceeds autonomously within the framework of the always-on P-L/D process. A hydromechanical model for control of endocytosis and exocytosis during osmotic and hydrostatic perturbations was presented recently (Mao et al., 2021), but its mechanosensitive fluxes of unspecified ions plus pressure-sensitive pumping of those ions does not constitute cellular ion homeostasis.

Arbitrarily, IT-CD_tsSAR_ is given a reservoir of 100 SA quanta (each 0.3 µm^2^) all of which are invaginated in the resting cell. When flattened in response to membrane tension, they maintain their identity (as if specialized proteins coat the SA quantum; Sinha et al., 2011, Singh et al., 2025). For computational simplicity, invaginated (also referred to as “retrieved”) quanta displace negligible (i.e., zero) cytoplasmic volume, have negligible (i.e., zero) capacitance and are impermeable to water and ions. When flattened, quanta are contiguous with the plasma membrane, but only the plasma membrane is elastic (a quantum’s SA is fixed at 0.3 µm^2^). For simplicity, the plasma membrane capacitance is unaffected by strain. The modeled SA reservoir here is small: if all 100 quanta flattened in IT-CD_tsSAR_, unstrained OA would be (0.3x100)+483.6=513.6 µm^2^ and, at the tensile strain limit, OA would be (0.3x100) + (1.04 x 483.6)= 532.9 µm^2^ (whereupon, at Vol_cell_= 1157 µm^3^, it would rupture).

The membrane trafficking events are modeled deterministically as all-or-none events that occur when specified flattening or retrieval criteria are met. A flattening strain value of 2% was chosen as being sufficiently intense to engage a plasma membrane "release" mechanism (an unspecified protein complex to which an invaginated quantum is attached). As with the point made regarding the tension-sensitivity used for **Model ii** (its sigmoid Prob_active_ function), we recognize that real cells would likely benefit (safety-wise) from mechanosensitive membrane trafficking machinery that responded to smaller strain values (just marginally above 0%, say, 0.1% or 0.2%). During shrinkage, retrieval occurs when excess area (i.e. floppiness) corresponds to the area of 3 quanta greater than the PSA for the cell’s present volume. Thus, for a given Vol_cell_, a retrieval occurs whenever OA-PSA = 3x0.3 µm^2^. The choice of "3 quantal areas" is arbitrary.

While swelling-induced membrane tension (strain) could directly facilitate exocytotic quantal flattening, retrieval, via endocytosis or pinocytosis, would require an energy-consuming process (as for caveolar trafficking (Sinha et al., 2011; there could be exceptions given that spontaneous cholesterol-mediated membrane tubulation occurs in certain situations (Mandal et al., 2024)). In any case, IT-CD_tsSAR_ does not track (ATP consumed)/(quantum retrieved), but if an ATP-dependent mechanism with a known stoichiometry was specified, tracking its consumption would be like that done for the 3Na^+^/2K^+^-ATPase in the P-L/D process.

**Figure 7i** plots Vol_cell_(t) for IT-CD_tsSAR_ (**Model iii**) during >80 min of down-shock followed by up-shock back to normal (-/+20 mM extose and -/+30 mM extose). Initial swelling and shrinkage rates (see insets) are as expected given the *wfc*P_H2O_ value. As **Figure 4A** shows, in −20 mM and −30 mM extose, the control system (IT-CD_plain_) ruptures after 17.6 s and 6.2 s, respectively. It can, further, be inferred from the **Figure 4A** dotted lines that if, counterfactually, plasma membrane elasticity was rubber ballon-like (so IT-CD_plain_ would not rupture at Vol_cell_=1061 µm^3^ but keep inflating till osmo-adjusted), it would converge to {Vol_cell_}=∼1075 µm^3^ in −20 mM extose and to {Vol_cell_}= ∼1120 µm^3^ in −30 mM extose. What lets IT-CD**_tsSAR_** safely inflate and osmo-adjust beyond 1061 µm^3^ (**Figure 7i**) is its ability to augment its SA as it inflates. **Figure 7ii, iii** shows that the first-time plasma membrane strain reaches 2%, a SA quantum (0.3 µm^2^) is added (the strain plot, **iii**, is for the −20 mM extose case). Thereafter, each time plasma membrane strain reaches 2% another flattening occurs, creating a sawtooth just below 2% strain (black line inset box). A second inset box (gray line) shows how this sawtooth appears when the model is modified so that SA quanta are elastic like the general plasma membrane; there, the strain sawtooth attains precisely 2% each time. Meanwhile, (**Figure 7i, iv,v,vi,vii**) the P-L/D process autonomously osmo-adjusts the inflating systems, bringing them towards steady-state in −20 mM or −30 mM extose.

In **Figure 7ii** (# of flattened quanta(t)), insets show that there are delays to first post down-shock flattening and to first post up-shock retrieval. These brief latencies are shorter for the larger osmo-perturbation. The down-shock latency reflects the time needed until swelling engenders 2% membrane strain (the chosen all-or-nothing flattening criterion) while the up-shock latency reflects the time required for membrane floppiness to meet the chosen retrieval criterion (i.e., "when OA exceeds PSA by three quantal areas, retrieve one quantum"). In a shrinking cell, by definition, membrane strain is always zero, as is tension.

If, at t=5000 s, IT-CD_tsSAR_ in −20 mM or −30 mM extose was up-shocked not back to its normal milieu (330 mOsm) as done here, but to, say 400 mOsm, it would retrieve the 46 or 89 that had flattened during swelling, thereafter, as shrinking (and osmo-adjustment) continued, it would get increasingly "wrinkly". Regardless of how floppy it might become, IT-CD_tsSAR_ (unlike giant unilamellar vesicles (Lipowsky,2018)) can invaginate only specialized "quantal" SA.

**Figure 7iii -vii** pertains to the -/+ 20 mM extose perturbation only. The key outcome for swelling IT-CD_tsSAR_ is the rudimentary but striking “membrane strain homeostasis” (hence membrane tension homeostasis) evident in **Figure 7iii**. While both Vol_cell_ and SA (inferred from # of flattened quanta) keep increasing for almost 50 minutes, membrane strain peaks ∼4 s into the down-shock. It then “sawtooths” over a ∼0.05% strain range just below 2% until up-shock is imposed. As the system slowly converges on osmo-adjusted steady-state, flattenings slow. This is evident, too, in the strain trajectory. Note how our large-valued all-or-none IT-CD_tsSAR_ flattening criterion ("respond only at 2% strain") prohibits further strain-relieving flattenings that would bring stably swollen IT-CD_tsSAR_’s resting strain closer to 0.

Upon instantaneous up-shock back to normal (at t=5000), membrane strain, from its steady-state value (hovering near 2%) drops to 0% (**Figure 7iii**) within 4 s; a detailed inset is not provided, but instead, note the inset for time to first retrieval (**Figure 7ii inset**). Though it lacks mechanosensitive nuance, IT-CD_tsSAR_ shows how a swelling or shrinking P-L/D system equipped with tsSAR machinery is rendered capable of autonomous membrane tension homeostasis. That autonomy is a direct consequence of continuous P-L/D based osmo-adjustment of Vol_cell_ (**Figure 7iv -vii**) plus the tension-sensitivity of IT-CD_tsSAR_ trafficking equipment. As it swells and shrinks, IT-CD_tsSAR_ is both regulating its SA and adjusting its Vol_cell_ (along with all P-L/D elements).

Note that IT-CDtsSAR’s osmo-adjusting trajectories (e.g., for Δ[K^+^]in(t), Δ[An*^-^*]in(t), **Figure 7v**) are like those for IT-CDplain (**Figure 4C**) and are distinctly unlike those for osmo-regulating IT-CDtsui (**Figure 5v**). Likewise, Vm(t) for IT-CDtsSAR (**Figure 7vii**) is like Vm(t) for IT-CDplain (**Figure 4C**) and unlike Vm(t) during RVD in IT-CDtsiu, (**Figure 5viii**).

While down-shock is eliciting membrane tension homeostasis, [Na^+^]_in_ decreases, causing ATP consumption (**Figure 7vi**) to decrease. Upon up-shock induced retrieval, both values normalize. Here, only energetics for IT-CD_tsSAR_’s osmo-adjusting P-L/D process are considered. With actual membrane trafficking, ATP-consumption would rise during retrieval due to ATP-consuming membrane-"grappling" proteins (like dynamin; Sinha et al., 2011).

### Model iv, IT-CDtsSAR+coiu: a different way to accomplish autonomous RVD

**Figure 8** shows how, with one change to the above-described tsSAR machinery, RVD is enabled The change links tension-sensitive trafficking of SA quanta to the loss or retention of insidol. An insidol uniporter is again required, but this version is NOT tension-sensitive. In **Model iv** (=IT-CD_tsSAR+coiu_), constitutively operative insidol uniporters (coiu) localize exclusively to the trafficking quanta. Since invaginated quanta are lumenless, the coius of IT-CD_tsSAR+coiu_ support insidol flux (exclusively an efflux, as insidol is absent externally) only when quanta are in their flattened state.

Whereas in −20 mM extose, IT-CD_tsSAR_ swells to ∼1075 µm^3^ (**Figure 7i**) and remains swollen, IT-CD_tsSAR+coiu_ swells (**Figure 8Ai**) for 26 s (to Vol_cell_=1061 µm^3^) then spontaneously starts shrinking. Autonomously, RVD in IT-CD_tsSAR+coiu_ has commenced (it is only co-incidental that RVD starts at the IT-CD_plain_ rupture volume, 1061 µm^3^). As IT-CD_tsSAR+coiu_ swells, quanta-flattening events soon commence. **Figure 8Aii -vi** details the events enabling RVD while **Figure 8Ai** and **8vii-x** reveal the underlying, always-on P-L/D feedback process. Throughout the swelling then shrinking phases of RVD, **Figure 8vii** and **Figure 8 viii** (which tracks all Δ[osmolyte]_in_) show charge- and osmo-balance being autonomously maintained.

**Figure 8Aii** shows that, precisely as for IT-CD_tsSAR_ (**Figure 7ii**), quantal flattening in IT-CD_tsSAR+coiu_ begins only after a 4 s post-perturbation latency (**Figure 8Ciii** plots this 4 s latency and the following 8 s at high resolution). Insidol efflux (**Figure 8Aiii, iv**), begins with the first flattening, declines sharply once flattenings stop, slows even further as retrievals begin, and ends when all quanta are retrieved.

Flattening events, having started at 4 s, with IT-CD_tsSAR+cou_ swelling safely, continue for only ∼22 more seconds. During that time, membrane strain sawtooths near 2% (**Figure 8Av**) as explained for **Figure 7ii**. Rupture is avoided jointly by the tsSAR machinery, which flattens 33 quanta in that 4-26 s interval (**Figure 8Aii**) and by the RVD machinery (insidol loss across those tension-flattened quanta). Then, consistent with the modeled flattening criterion, flattenings cease when ongoing insidol loss keeps plasma membrane strain from reaching 2%. Over the next ∼225 s, insidol loss then continues to relieve strain (**Figure 8Av, vi, insets**) till, at the asterisk, the membrane has finally become floppy enough to allow for the first SA quantum retrieval.

The full **Figure 8Avi** trajectory (3000 s) reveals something new: in the course of accomplishing (1) RVD, and (2) membrane tension homeostasis (for ∼20 s; **Figure 8Av**), IT-CD_tsSAR+coiu_ also autonomously accomplishes (3) mechano-osmotic S*A regulation.* By this we mean that SA added during the RVD swelling is retrieved during shrinkage, with both facets of this SA regulation proceeding autonomously.

Labeling within the **Figure 8Avi** inset highlights membrane stress conditions before, during and after the “flattening plateau" of **Figure 8Aii**. During the plateau, membrane (augmented with SA quanta, but nevertheless experiencing strain) begins to relax (**Figure 8v inset**) due to continuing loss of insidol (**Figure 8Aiii**) + H_2_O (**Figure 8Ai**), while P-L/D system feedbacks maintain balanced ion fluxes (**Figure 8viii**). Over this time period, as always, NAn^-^, the Donnan effector quantity is fixed. This constrains the currents and thus the Δ[Cl^-^]_in_, Δ[K^+^]_in_ and Δ[Na^+^]_in_ trajectories and thereby explains Δ[An^-^]_in_(t) (**Figure 8vi, vii**). Since both ion permeabilities and [ionX]_ext_ are fixed; accordingly, the V_m_ transient during RVD in IT-CDtsSAR+coiu (**Figure 8Ax**) is explicable in the same manner as for **Model ii** (**Figure 5**).

When strain slackens enough for the retrieval criterion to be met, insidol-permeant quanta begin to be retrieved (at the asterisk shown twice in **Figure 8Av**, which corresponds to the end of the plateau in **Figure 8Aii**). During retrieval, insidol efflux continues, slowing, then finally ceasing when all previously flattened quanta are retrieved. At the point when the last retrieval happens, insidol loss has left the cell mildly hypo-osmotic relative to the external (-20 extose) milieu (as seen too in IT-CD_tsiu_ (**Model ii**, **Figure 5**)). Accordingly, when IT-CD_tsSAR+cou_ finally attains its fully regulated steady-state in −20 mM extose, {Volcell}regulated-20mMextose is slightly less than {Volcell}original. This small difference is fully resolved in the **Figure 8Biii** Volcell trajectories (recall that {Volcell}original = 1000 µm^3^).

**Figure 8Bi-iii,Ci** plots Volcell(t) for IT-CDtsSAR+coiu (in −20 mM extose) for three *wfc*PH2O values and for three P_insidol,*Qm*_ values (defined in **Methods**). This shows, the relative complexity of IT-CD_tsSAR+cou_ notwithstanding, that its RVD mechanism is robust. For *wfc*P_H2O_ values differing across two orders of magnitude (**Figure 8B**), RVD proceeds normally. Increasing *wfc*P_H2O_ 10-fold above the standard value has little effect on the onset of RVD and its subsequent speed. But with *wfc*P_H2O_ 10-fold smaller than the standard value, both the onset of RVD and its speed are substantially slower. There, water flux rate-limits the membrane trafficking process that regulates insidol loss. These systems operate coherently, shedding almost the same quantity of insidol across the 10-fold *wfc*P_H2O_ range, albeit with slightly less insidol retention (numbers in the figure legend) and thus a slightly smaller final Vol_cell_ (**Figure 8Biii**) for the smallest *wfc*P_H2O_.

To emphasize how Pinsidol,*Qm* (across a 25-fold range) affects trafficking dynamics, **Figure 8Ci, ii-v** details Vol_cell_(t) plus trajectories for # of flattened quanta. In effect, this reveals that during the RVD retrieval regime, the P-L/D supported osmo-regulatory process is the major determinant of membrane trafficking dynamics. Given that shrinkage begins quickly in all cases, this would be almost impossible to realize without the simultaneous flattening trajectories provided by CD approach modeling. Prior to flattening of any quanta, a system’s P_insidol,*Qm*_ value is, of course, irrelevant and so, as **Figure 8Civ** shows, latencies to first flattening are identical. Then for the next 5-6 seconds, H_2_O influx so strongly dominates Vol_cell_(t) that flattening rates are almost indistinguishable regardless of P_insidol,*Qm*_. But, at 17, 26 and ∼35 s post-perturbation (for decreasing P_insidol,*Qm*_ values: 1.5, 0.3 and 0.06 µm/s) Vol_cell_ peaks (at 1056, 1061 and 1063 µm^3^) having caused flattening of 28, 33 and 36 quanta. P_insidol,*Qm*_ has a dramatic impact on the flattening plateau duration (the period over which membrane tension homeostasis is achieved) and the subsequent time course for quantum retrieval, and thence, overall, for the RVD time course.

For the three P_insidol,*Qm*_ values tested (1.5, 0.3 and 0.06 µm/s) the membrane-trafficking based RVD process returns OA (the quantity plotted in **Figure 8vi**) to its initial value (483.6 µm^2^) in ∼5 min, ∼20 min and ∼3 hours. But, having retrieved the last of their 28, 33 and 36 quanta (at t=575, t=2137 and t=10,725 seconds respectively), these systems are not quite at steady-state. Regardless of P_insidol,*Qm*_ value, the last quantum retrieval (of 0.3 µm^2^) necessarily occurs when OA>PSA by 3 quantal areas: specifically, when OA = 483.9 = 0.3 + 483.6 µm^2^ and PSA = 483.9 – 3x0.3 = 483.0 µm^2^. With retrievals completed, Vol_cell_ (having initially been 1000 µm^3^) is 998.14 µm^3^ (consistent with the PSA of 483.0 µm^2^). Insidol efflux (from the initial pool of 25000 amol) stops. As explained in the context of **Model ii** (IT-CD_tsiu_), if 5000 amol insidol remained, IT-CD_tsSAR+coiu_ would converge on 1000 µm^3^ at its regulated −20 mM extose steady-state. However, for P_insidol,*Qm*_ =1.5, 0.3 and 0.06 µm/s, small efflux overshoots occur prior to the last retrieval, so only 4298, 4388 and 4483 amol insidol remain, respectively. The consequence of these small efflux overshoots is cells that are marginally hypo-osmotic. As always, NAn^-^ is unchanged. Once P-L/D osmo-adjustment balances charge and osmolytes, cells converge on regulated set-points whose {Vol_cell_}_regulated-20extose_ values are 997.4, 997.8 and 998.1 µm^3^.

Thus, in **Figure 8C**, a relatively complex set of insidol efflux procedures operating across a 25-fold P_insidol,Qm_ range, yields coherent RVDs with time courses spanning a >30-fold range. We have provided details not because the quantities are inherently important but to illustrate how, if desired, CD approach modeling enables tracking of all minutiae. Having simultaneous trajectory sets contributes enormously to understanding the crosstalk among cellular processes underlying the mechanosensitive membrane trafficking. Viewing only Vol_cell_(t), the classic RVD trajectory, one would have little understanding of when membrane strain is changing rapidly or slowly or is temporarily semi-stabilised. Such information is critical to understanding how the osmo-mechanical perturbation and the cell’s P-L/D response to it regulates the status of the cell’s membrane quanta and its method of using them to avoid rupture and reestablish an acceptably small volume.

## Discussion

### The P-L/D process past and present

Animal cells arising from cell wall-free archaeal/bacterial antecedents had ion channels and Na^+^/K^+^ ATPase pumps (Stein, 2002; Dibrova et al., 2015; Peluffo and Hernández, 2023; Palmgren, 2023). Sequestered within their fragile distensible plasma membranes were cytoplasmic Donnan effectors, membrane-impermeant ionic biomolecules indispensable to cellular existence. Because it would have helped these membrane-enclosed "biomolecule communities" avoid swelling-to-rupture, the P-L/D feedback mechanism evidently emerged as the basis for animal cell ion homeostasis. The P-L/D mechanism remains imperative for animal cells because it offers safety TO cellular Donnan effectors and not, as textbooks, detailing their role in "death by Gibbs-Donnan Equilibrium", can seem to suggest, FROM them. As heritable pump and leak traits first took hold, the ability to keep Vol_cell_ safely-small would have been paramount. But control over Vol_cell_ would have been accompanied by production of characteristic values for [ionsX]_in_ and V_m_. Exploiting these felicitous heritable "side-effects" would have spurred new elaborations. Present-day animal cells are enormously diverse but remain absolutely dependent on a continuously operating P-L/D mechanism. Many of their physiological processes involve transmembrane solute and water fluxes and as such, must integrate cohesively with the always-on P-L/D mechanism. Here, we use CD approach modeling in a biophysical toy system to demonstrate how P-L/D feedbacks interact with regulatory machinery to enable, 1) osmo-mechanically driven cell volume regulation (specifically, two different mechanisms for RVD, one of which gives rise to surface area regulation as a "side-effect"), and 2) osmo-mechanically driven membrane tension homeostasis (based on mechanosensitive membrane trafficking).

### Using CD approach modeling to probe how the P-L/D mechanism interacts with other cell machinery

CD approach models simultaneously monitor all elements of a perturbed P-L/D system. Here, the perturbations are strictly osmotic and the trajectories (based on 0.02 s time-steps) depict tens of minutes. Of course, diverse perturbation types and time-steps can, be used, so that, for instance, single action potentials (Morris et al., 2022) or cell fates for days following brain injury (Dijkstra et al., 2016) can be resolved. Simultaneous trajectory sets follow every P-L/D system element, any add-on cellular machinery and parameters relevant to their operation (e.g., examples here include "membrane strain" and "# of quanta flattened"). To help clarify/resolve cause-and-effect relations not readily discernible in the global trajectories, we plot portions of many trajectories at higher resolution.

Before modeling autonomous RVD, we employ some established CD models to illustrate the inherent osmo-sensitivity of the entire P-L/D process. **Figure 2** shows than how an osmo-perturbed cell converges on an osmo-adjusted set-point depends on its resting ion permeability profile. SM-CD and WD-CD, for instance, have identical C_m_, input impedance, {V_m_}_initial_ {Vol_cell_}_initial_, Pumps, and Donnan Effectors. Only their "Leak" profiles (P_Na_:P_K_:P_Cl_) differ. This results in dramatically different flux patterns and rates of converging on osmo-adjusted steady-states.

For that figure, it was critical that water flux not be rate-limiting, so the unphysiologically high water "permeability" (*wfc*P_H2O_) used there was appropriate. Not so when addressing cell physiological processes such as RVD; **Figure 3** shows that reducing *wfc*P_H2O_ by four orders of magnitude yields biologically realistic swelling rates.

**Figure 4** introduces IT-CD_plain_ (**Model i**), a spherical toy model designed to facilitate demonstrations of a P-L/D system during mechano-osmotic regulation. The cell’s "control" (unregulated) behavior is established as IT-CD_plain_ shrink and swell time courses for a range of osmo-perturbation intensities. Trajectory sets for an up-shock perturbation and a down-shock perturbation (the latter too small to cause membrane rupture) show IT-CD_plain_ autonomously osmo-adjusting its P-L/D set-point.

Next, in **Figures 5** and **6**, comes IT-CD_tsiu_ (**Model ii**). This is IT-CD equipped with tension-sensitive insidol uniporters. First an osmo-perturbation that ruptures IT-CD_plain_ is shown to elicit autonomous RVD in IT-CD_tsiu_. Then parameters and perturbations are varied to help show what is responsible for autonomous cell-shrinkage in the hypo-osmotic milieu.

**Figure 7** shows an IT-CD variant equipped for osmo-mechanically driven membrane trafficking. Supplied with a rudimentary tension-sensitive Surface Area Regulator, it becomes IT-CD_tsSAR_ (**Model iii**). IT-CD_tsSAR_ survives down-shocks that rupture IT-CD_plain_ because, as it swells, it progressively adds quanta of SA. This is tracked by a new trajectory, "# of flattened SA quanta". A membrane strain (thence tension) trajectory, meanwhile, shows a newly-emerged phenomenon: swelling IT-CD_tsSAR_ achieving rudimentary membrane tension homeostasis. Even as swelling continues, membrane tension rapidly stabilizes. Upon a subsequent return to the normal milieu, shrinkage begins. Now, each time the membrane’s continually monitored "floppiness" merits it, a quantum that had flattened during swelling is retrieved. The rate of P-L/D osmo-adjustment sets the pace for the membrane trafficking events.

In **Figure 8**, IT-CD_tsSAR_ acquires one new feature, but two new physiological traits. The new feature: constitutively operative insidol uniporters in its quanta, making it IT-CD_tsSAR+coiu_ (**Model iv**). Trait #1 is RVD, and trait #2 is SA regulation (meaning that SA quanta added during swelling are autonomously retrieved during the shrink-phase of RVD). IT-CD_tsSAR+coiu_’s simultaneous trajectory sets reveal the continuous cross-talk among tension-sensitive membrane trafficking, RVD machinery (quanta-resident insidol uniporter), and the always-on P-L/D process. Determinants of regulatory dynamics (what sets the pace for swelling then, with RVD underway, for shrinking?) are probed by varying water and insidol permeability values. Regulatory set-point is established by monitoring the system in the hypo-osmotic milieu till a new steady-state is achieved. Full trajectory sets show that convergence on any regulated steady-state occurs autonomously via the always-on P-L/D process.

How do strictly osmotic perturbations cause V_m_ changes? Trajectories in **Figures 2-8** show that (with P_Cl,_ P_K_, P_Na_ and [ionX]_ext_ all fixed) P-L/D systems subjected to down- or up-shocks produce transient K^+^, Cl^-^ and Na^+^ currents that sum to the small net membrane current, I_total_(t). As systems converge on their osmo-adjusted or osmo-regulated steady-states, this I_total_(t) charges/discharges C_m_. In osmo-adjusting cells (**Figures 2,3, 4,7**) the outcome is a sustained ΔV_m,_ whereas for osmo-regulatory RVDs (**Figures 5,6, 8**) it is a transient depolarization (detailed in **Figure 5ix, x,xi**); for example, for the same down-shock, see the sustained IT-CD_tsSAR_ depolarization (**Figures 7**) versus the transient IT-CD_tsSAR+coiu_ depolarization (**Figure 8**). In conjunction with the Python code (to be provided at ModelDB as **PLDmechCD**), the P-L/D CD platform modeling detailed here and previously (Morris et al., 2022), can be used as a basic readily modifiable CD approach tool kit/tutorial. Suitably parameterized, PLDmechCD could be used to probe diverse regulatory processes, including, where relevant, those in excitable cells. Venkova et al., (2022) address volume changes in migrating adherent cells. Having ruled cortical contractile forces insufficient to expel the quantity of H_2_O needed to account for Vol_cell_ decreases during cell spreading, they conclude that a mechano-osmotic feedback variant of the P-L/D process must undertake some form of RVD. Modeling there does not track all elements of the proposed mechanism, but this could be undertaken with an appropriately configured PLDmechCD. The "tool kit" could, equally, be used to amplify existing cell models that invoke transmembrane ion and water fluxes without depicting the P-L/D process. A case in point: hydrostatic modeling by Mao et al. (2021) of tension-sensitive membrane trafficking. Another situation: poroelastic osmoregulation of cell volume (Esteki et al., 2021). There, upon osmotic shocks, cytosolic rheology plus "fluid" permeation rates through the membrane and cytoplasm predict aspects of cell volume dynamics. Because cytosolic flows relevant to cell migration occur, abetted by cortical tension, Malboubi et al. (2026) suggest, "poroelastic properties need to be accounted for in models of the cell".

Reciprocally, a cell model that comprehensively links osmoregulation and cell migration to cellular poroelasticity, would need, at its foundation, the always-on inherently osmo-sensitive P-L/D process.

The excitable P-L/D models revisited here, though kept at subthreshold voltages for **Figures 2,3**, are designed for studying ion homeostasis/excitability interactions (see Dijkstra et al., 22016; Kalia et al., 2021; Morris et al.,2022). Accordingly, the PLDmechCD tool kit is ready-made to address, for example, an issue raised by Weerdmeester et al.(2026) who posit that the "electrogenicity of the Na^+^/K^+^-ATPase poses challenges for computation in highly active spiking cells". The electro-diffusive (not ohmic) driving forces of PLDmechCD are optimal for exploring the limits of excitability and its attendant metabolic load (Kotler et al., 2022; Zang and Marder, 2022). To assess impacts of pump stoichiometry, simultaneous trajectory outputs from PLDmechCD (V-dependent gating parameters, ligand-activated permeabilities, the pump-rate determinant [Na^+^]_in_, V_m_, and all other set-point elements plus any regulatory machinery) would be ideal.

PLDmechCD could address some consequences of cells’ circadian rhythmicity (Stangherlin et al., 2021; Seshadri and Doucette 2021; Rodan, 2024) namely, that in some cells, 6-20% of the cellular proteome, much of it soluble, is under circadian control (Stangherlin et al., 2021; Stangherlin, 2023). "For cell viability, and to maintain volume within narrow limits", Stangherlin (2023) points out, "the daily variation in osmotic potential … must be counterbalanced… [*via regulation of the*] transport of Na^+^, K^+^, and Cl^-^ through differential activity of … cotransporters." The implication: in these cells, a rhythmic (limit-cycle) iso-osmotic P-L/D volume regulation prevents problematic Vol_cell_ oscillations that would otherwise bye caused by circadian NAn^-^ oscillations. As indicated in the **Axioms** section of **Methods**, cardiomyocytes have a fast beat-to-beat P-L/D limit-cycle set-point (Cha and Noma, 2012). For cardiomyocytes that also exhibit circadian soluble protein oscillations (Fong et al., 2021; Stangerlin et al., 2021) there would be a fast (excitability-driven) P-L/D limit cycle embedded in a 4-5 orders of magnitude slower (circadian, NA^-^ oscillation driven) P-L/D limit-cycle. Given the extensive overlap of P-L/D set-point elements for these two oscillators, this system might show traits of fast-slow coupled oscillators (e.g., see Powell et al., 2021). In this arena, a further cell process that could impinge on these P-L/D processes is what Rollin et al., (2023) call "homeostasis between amino acids and proteins"; PLDmechCD could include assorted amino acid species as components of the system’s collection of charged and/or uncharged osmolytes.

Finally, the PLDmechCD tool kit could be used in connection with volume regulation during the cell-cycle. For dividing cells, so-called "cell size homeostasis" is a major issue. Cells undergoing mitosis are necessarily subject to the constraints of the always-on P-L/D process. A key issue (as for circadian variations in the soluble proteome) is the need to appropriately regulate cell volume and membrane tension as soluble proteins quantities increases (Perez Gonzalez et al., 2018; Wang et al., 2021; Cadart et al., 2022; Zheng et al., 2024; Liu at al., 2024).

Not infrequently, the inextricable integration of the cellular "homeostases" for ions, volume and steady-state membrane potential gets overlooked. In cancer, cellular ion homeostasis goes awry (Shiozaki et al., 2017; Fuest et al., 2022). This impairment, Fnu and Weber (2021) emphasize, is not only a key consequence of the core program of metastatic gene expression, but its most poorly elucidated component: "Cancer metastasis is accompanied by abnormalities in K, Na, [and] Cl homeostasis and by changes in V_m_ and water uptake". Attempts to understand and address these interacting P-L/D abnormalities piecemeal --"fix K^+^ homeostasis", "fix V_m"_, "fix water homeostasis", etc --would be unproductive. The autonomous P-L/D mechanism is the platform on which all processes involving cell solutes, cell voltage and cell volume operate; as such, PLDmechCD could be a widely useful tool. For a living animal cell, the P-L/D process is not optional, it is an essential determinant of survival.

## Acknowledgements

We acknowledge financial support from Natural Sciences and Engineering Council (Canada; grant RGPIN-06835-2018 to B. Joos) and support from the Ottawa Hospital Research Institute (to C.E. Morris).

The authors declare no competing financial interests. We are grateful to Christopher Miller and to Linda R Mills for their thorough reading of the manuscript and helpful suggestions.

## Supplementary figure and information

**Figure S1.**
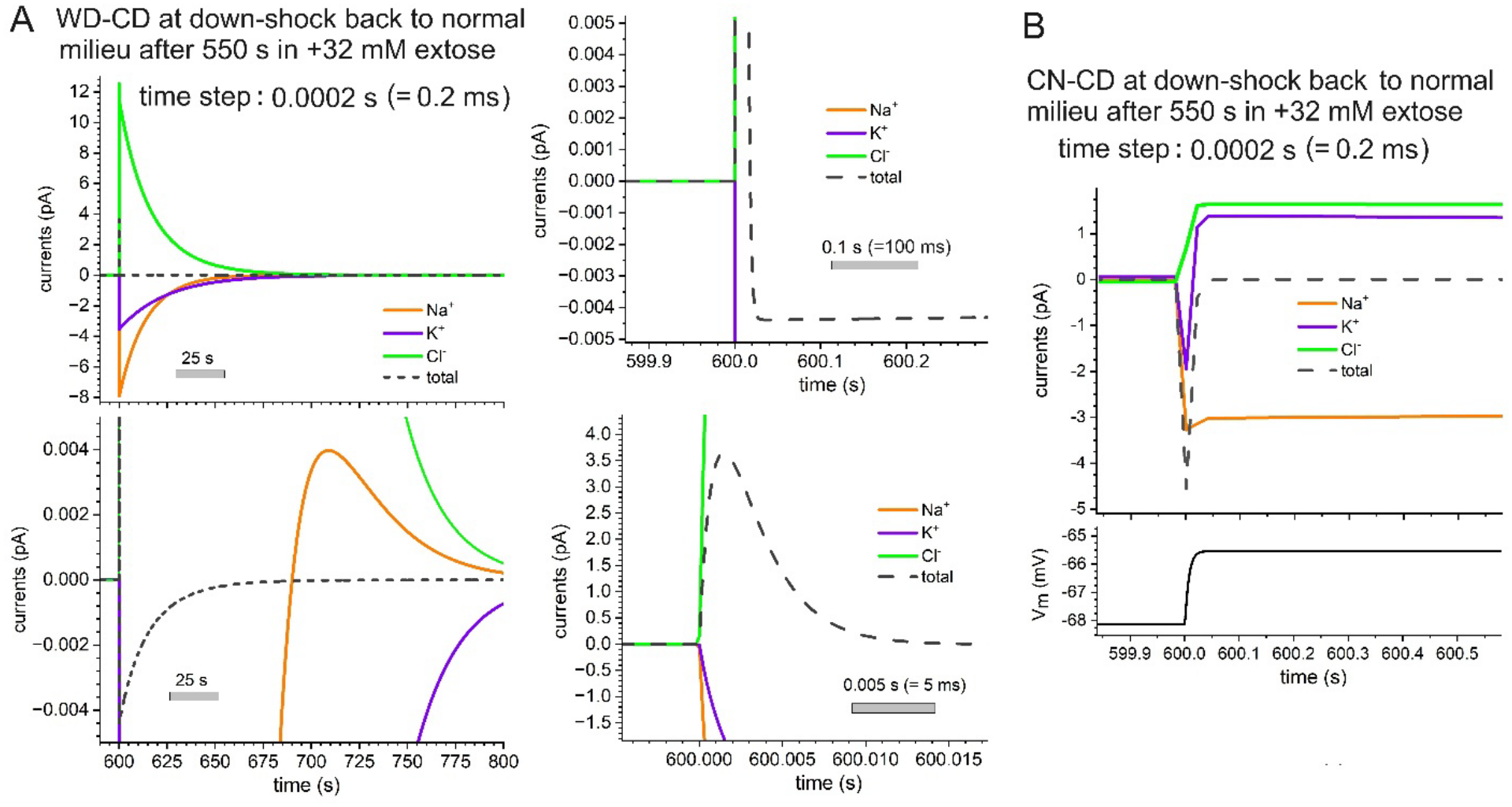
Recomputing the WD-CD and CN-CD osmo-perturbation trajectories of Figure 2 using a time step 1000X shorter than normal (which is 0.2 s) to more fully resolve the non-zero components of I_total_(t) that are responsible for V_m_(t). **A**, For WD-CD at the down-shock transition (see asterisks in Figure 2Bii), I_X_(t) computed with a 0.0002 s time-step, and plotted with various time and current resolutions, as labeled. **B,** for CN-CD I_X_(t) and V_m_(t) in the first half-second after in instantaneously imposed down-shock.

Further information about the Figure 2 CD models and their response to osmo-shocks.

**Figure 2** osmo-shocks do not engage voltage-gated channels in SM-CD or WD-CD, so these plots can be regarded as osmo-adjustment trajectories of non-excitable cells. Likewise for CN-CD and MN-CD, except that there, a very small "window conductance" contributes to P_Na_ and thus to initial V_rest_ (={V_m_}). While the **Figure 2** models’ permeability profiles (**Table 1**) differ, they have identical capacitance (C_m_), pump characteristics, *wfc*P_H2O_ (i.e., “water permeability”) and {Vol_cell_}_initial_ (except for MN-CD, as shown). This makes for biophysically informative trajectory comparisons during convergence toward osmo-adjusted steady-states. For ion homeostasis, ion permeabilities, not membrane conductances, are key; as detailed by Morris et al., (2022), SM-CD and WD-CD have identical V_rest_ ({V_m_}) and identically low input impedances (=high conductances) but different absolute permeabilities. This renders steady-state fluxes in SM-CD “Donnan dominated”, and those in WD-CD “Pump-Leak dominated” (hence low-cost versus high-cost; compare ATP-consumptions). Except that MN-CD lacks the KCl co-transporter found in CN-CD (yielding the larger MN-CD {Vol_cell_}), these two are identical; both have high-cost Pump-Leak dominated steady-state fluxes.

During the 550 s up-shock, SM-CD and WD-CD converge on osmo-adjusted set-points, but for CN-CD and MN-CD osmo-adjustment is slower and incomplete at 550 s. For all, down-shock back to the normal external milieu elicits reverse osmo-adjustment trajectories.

Since **Figure 2** illustrates how ion permeability profiles affect P-L/D osmo-adjustment trajectories, the excessively large water permeability (*wfc*P_H2O_) used is biophysically helpful; used with instantaneous osmo-perturbations, it makes the initial ΔVol_cell_(t) step-like. Note that within milliseconds of up-shock to +32 mM extose, Vol_cell_ shrinks by ∼10% (blue step-like traces), then, for the next 550 seconds, each model osmo-adjusts according to its particular ion permeability profile. Vol_cell_ trajectories replotted vertically-expanded and horizontally-compressed emphasize this. An initial precipitous loss of cell water concentrates all cytoplasmic solutes; Δ[K^+^]_in_ is ∼+16 mM (and, not shown, likewise for Δ[An^-^]_in_) while Δ[Na^+^]_in_ is (depending on model) ∼+0.25 to +1.0 mM. Because pumping is steeply sensitive to [Na^+^]_in_ (see plot in Fig. 4A, Morris et al., 2022), the small abrupt ↑[Na^+^]_in_ transients yield small abrupt (model-specific) ↑ATP consumption transients. On-going Na^+^-extrusion then takes systems towards their {[Na^+^]_in_}_adjusted(+32mMextose)_ and thus {ATP consumption}_adjusted(+32mMextose)_ values

## Notes

### Competing Interest Statement

The authors have declared no competing interest.

